# Ataxin-2 and EDC3 compete for DDX6 binding with opposing effects on condensation

**DOI:** 10.64898/2026.12.25.776020

**Authors:** Daan Overwijn, Isabel Solheim, Kerstin Dörner, Giulia Basile, Nicole Beuret, Maria Hondele

## Abstract

Processing bodies (P-bodies) are cytoplasmic granules of translationally repressed mRNPs whose assembly depends on the DEAD-box ATPase DDX6. Several P-body regulatory factors bind overlapping surfaces on DDX6, yet how their competition influences P-body formation remains poorly understood. Here, we show that the LSm-associated domain of the neurodegeneration-associated protein Ataxin-2 (ATXN2) binds the DDX6 helicase core and suppresses DDX6 condensation in vitro by limiting RNA binding and self-association. Mutations that weaken DDX6 binding reduce ATXN2’s ability to suppress DDX6 condensation in vitro and P-body formation in cells. ATXN2 also competes with the P-body assembly factor EDC3 for DDX6 binding. In contrast to ATXN2, EDC3 promotes co-condensation with DDX6, forming assemblies less sensitive to ATXN2-mediated suppression. Consistent with these opposing effects, DDX6–EDC3 complexes concentrate in P-bodies, whereas complexes with ATXN2 are largely dispersed in the cytoplasm. Together, these findings support a model in which competition for a shared helicase surface balances assembly-promoting and assembly-limiting interactions to regulate P-body assembly.

## Introduction

Cytoplasmic RNA granules dynamically assemble and disassemble in response to cellular cues, redistributing mRNAs and their associated proteins between condensed and dispersed states (Ripin & Parker, 2023; Alberti & Hyman, 2021; Overwijn & Hondele, 2023). Among the best-characterized assemblies are processing bodies (P-bodies), which concentrate translationally repressed mRNPs and factors involved in mRNA storage and decay (Riggs et al, 2020; Decker & Parker, 2012). While numerous molecular interactions that promote P-body assembly have been identified, it remains poorly understood how cells balance interactions that promote and oppose condensation to regulate P-body dynamics.

A central regulator of cytoplasmic mRNP organization is DDX6 (also known as RCK/p54; Dhh1 in yeast), a conserved RNA-dependent, condensate-forming DEAD-box ATPase that contributes to the assembly and dynamics of both P-bodies and stress granules (Minshall et al, 2009; Ayache et al, 2015; Mugler et al, 2016; Majerciak et al, 2023; Ripin et al, 2024). DDX6 participates in translational repression and mRNA decay (Coller & Parker, 2005; Chu & Rana, 2006; Weber & Chang, 2024) and contributes to the partitioning of mRNPs between translating and repressed states, including their incorporation into P-bodies (Luo et al, 2018; Kamenska et al, 2016; Ernoult-Lange et al, 2012). Interactions of DDX6 with regulatory proteins such as EDC3, LSM14A, and 4E-T favor P-body assembly (Tritschler et al, 2009; Ayache et al, 2015; Brandmann et al, 2018; Bearss et al, 2021). By contrast, in yeast, Not1 (CNOT1 in humans) stimulates ATP hydrolysis by Dhh1, thereby promoting P-body disassembly (Mathys et al, 2014; Mugler et al, 2016; Hondele et al, 2019). Notably, P-body promoting factors share binding interfaces on the C-terminal RecA domain of DDX6 (Tritschler et al, 2009; Ozgur et al, 2015; Brandmann et al, 2018; Braun et al, 2026). Whether this shared surface also accommodates interactions that oppose DDX6 condensation, and how competition between binding partners influences granule assembly, remains unclear.

Ataxin-2 (ATXN2) is a conserved RNA-binding protein involved in translational control, mRNA stability, and the regulation of both stress granules and P-bodies (Yokoshi et al, 2014; Li et al, 2024; Costa et al, 2024). ATXN2 contains an RNA-binding LSm domain and an adjacent LSm-associated (AD) domain that modulates its RNA-binding properties (Yokoshi et al, 2014; Zhang et al, 2025), as well as a PAM2 motif that mediates interaction with the cytoplasmic poly(A)-binding protein PABPC1 and promotes ATXN2 recruitment to stress granules (Boeynaems et al, 2023; Kozlov et al, 2010; Key et al, 2025). Expansion of a polyglutamine (polyQ) tract in ATXN2 is linked to neurodegenerative disease, causing spinocerebellar ataxia type 2 (SCA2) and increasing the risk for amyotrophic lateral sclerosis (ALS) (Elden et al, 2010; Costa et al, 2024; Paulson et al, 2017). ATXN2 interacts with DDX6, and altered ATXN2 levels or ATXN2 aggregation can sequester DDX6 and disrupt P-body homeostasis (Nonhoff et al, 2007; Wang et al, 2024). These observations raise the possibility that ATXN2 is one of the factors that actively shifts the balance between interactions that promote and oppose DDX6 condensation and P-body assembly.

Here, we combine structure-based predictions with biochemical and cellular approaches to investigate how ATXN2 regulates DDX6 condensation. We show that ATXN2 engages a surface on the DDX6 helicase core involved in interactions with P-body assembly-promoting factors. Binding of ATXN2 to DDX6 reduces both RNA binding and self-association of DDX6, thereby limiting its condensation in vitro. Moreover, ATXN2 directly competes with EDC3 for DDX6 binding, and EDC3 renders DDX6-containing condensates less sensitive to ATXN2-mediated suppression. In cells, DDX6–ATXN2 complexes are largely dispersed throughout the cytoplasm, whereas DDX6–EDC3 complexes are enriched in P-bodies. Together, our findings illustrate how competition between regulatory proteins can tune DDX6 condensation and thereby regulate P-body assembly.

## Results

### ATXN2 binds DDX6 and suppresses DDX6 condensation in vitro

DDX6 is a core component of P-bodies and forms condensates in vitro (Minshall et al, 2009; Ayache et al, 2015; Hondele et al, 2019). Given that ATXN2 interacts with DDX6 and its overexpression has previously been shown to reduce P-body formation in cells (Nonhoff et al, 2007; Wang et al, 2024), we investigated whether ATXN2 directly modulates DDX6 condensation in a reconstituted system.

To map the candidate DDX6-binding region of ATXN2, we generated AlphaFold models of the ATXN2-DDX6 complex, which consistently predicted contacts involving the LSm and LSm-associated (AD) domains of ATXN2 (Figs. 1A and EV1A). Guided by these predictions, we generated three ATXN2 truncation constructs: ATXN2^257-477^ encompassing both the LSm and AD domains; ATXN2^350-477^ comprising the full AD domain; and ATXN2^388-470^ encompassing only part of the AD domain (Figs. 1B and EV1B). In vitro pulldown assays confirmed that all three fragments interact with DDX6, albeit to different extents (Fig. 1C).

**Figure 1.**
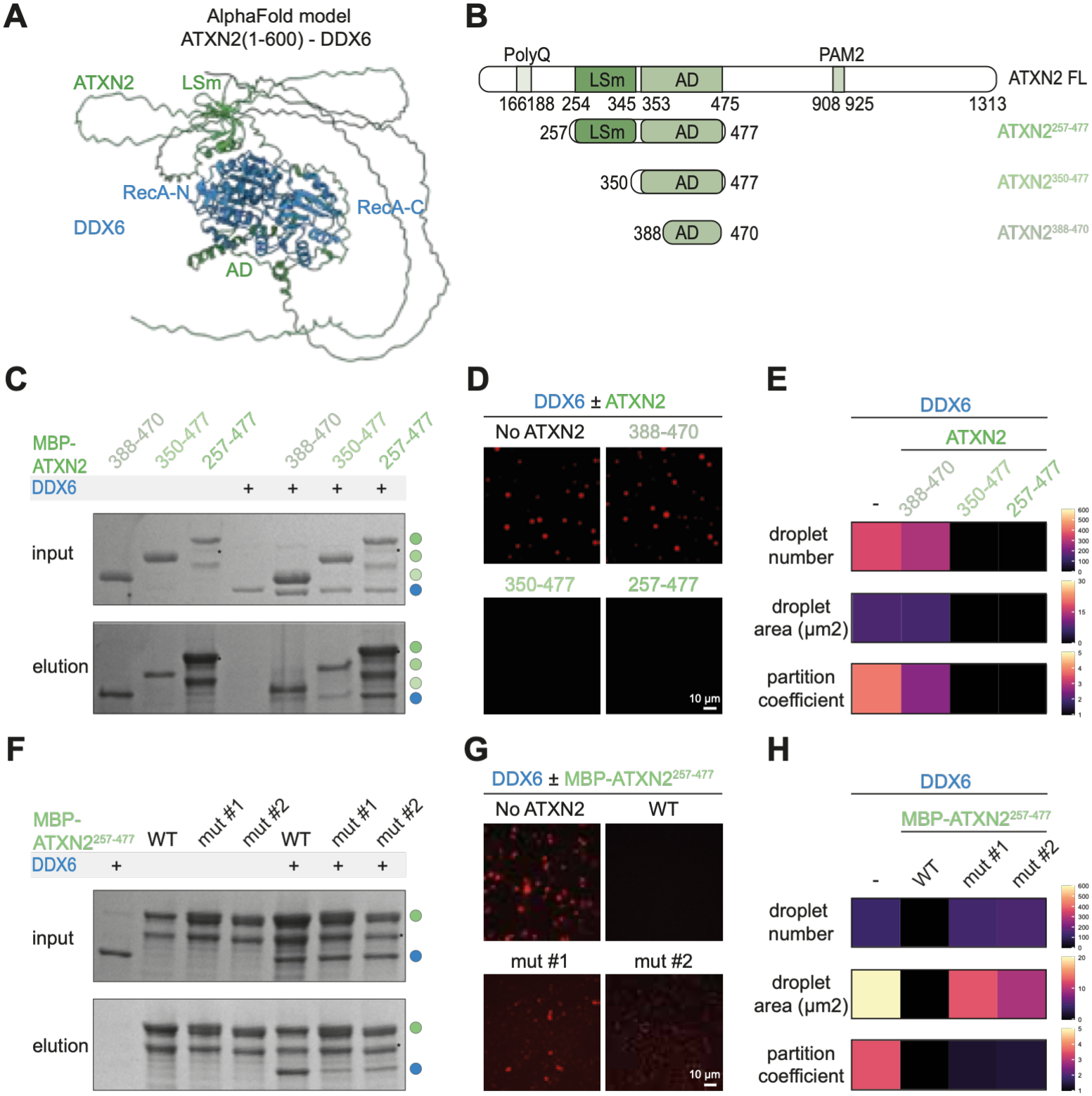
ATXN2 suppresses DDX6 condensates in vitro through direct interaction. (A) AlphaFold-predicted structural model of ATXN2 (residues 1–600) in complex with DDX6 with accompanying PAE plotted in Fig. EV1A. (B) Schematic representation of the domain organization of full-length ATXN2 and the truncation constructs used in this study. (C) MBP pulldown assays of MBP-tagged ATXN2 truncations (residues 388–470, 350–477, and 257–477) with purified DDX6. N = 3. (D) DDX6 in vitro condensation assays with 7.5 µM DDX6 untagged + 1% DY-647-P1 labeled DDX6 spike-in 25 mM sodium phosphate buffer at pH 6.2, 100 mM NaCl 2 mM MgCl_2_, 0.5 mg/mL BSA, 0.05 mg/mL poly(U), 0.5 mM ATP, 0.5 mM DTT in presence or absence of 7.5 µM of the indicated ATXN2 truncations after 30 min incubation. N=3 Scale bar: 10 µm. (E) Quantification of condensation assay shown in (D) including number of condensates, droplet area and partition coefficient. (F) MBP pulldown assays assessing DDX6 binding to wild-type (WT) ATXN2(257–477) and two mutants targeting the predicted DDX6-binding interface: mutant #1 (W374A, N405A, Y409A, Y422A, T423A, E461A, N462A) and mutant #2 (W374A, N405A, Y409A, S413A, T414A, Y415A, E461A, N462A). Both mutants include W374A, targeting an additional predicted contact with DDX6 that is absent in the shortest ATXN2^388-470^ construct. N = 3 (G) DDX6 in vitro condensation assays with 7.5 µM DDX6 untagged + 1% DY-647-P1 labeled DDX6 spike-in 25 mM sodium phosphate buffer at pH 6.2, 100 mM NaCl, 2 mM MgCl_2_, 0.5 mg/mL BSA, 0.05 mg/mL poly(U), 0.5 mM ATP, 0.5 mM DTT. Where indicated 7.5 µM MBP-tagged ATXN2^257-477^ or DDX6 interface binding mutants, MBP-ATXN^257-477, mut1^ and MBP-ATXN^257-477, mut2^ were added. N=3. Scale bar: 10 µm. (H) Quantification of condensation assay shown in (G) including number of condensates, droplet area and partition coefficient.

We next examined whether ATXN2 binding influences DDX6 condensation in vitro. ATXN2^350-477^ and ATXN2^257-477^ markedly reduced DDX6 condensate formation, whereas the shorter ATXN2^388-470^ fragment had little effect despite retaining DDX6-binding capacity (Figs. 1D,E). Thus, the AD domain is sufficient to suppress DDX6 condensation, whereas detectable binding alone does not necessarily confer this activity. The differential effects of the two AD fragments suggest that sequences outside residues 388–470 contribute to the suppression of DDX6 condensation.

Closer inspection of the AlphaFold-predicted interface identified several ATXN2 residues positioned to contact the DDX6 helicase core. To assess their functional importance, we introduced two partially overlapping sets of alanine substitutions into the AD domain of ATXN2^257-477^ (Figs. EV1C, D), targeting seven residues in mutant 1 (W374A, N405A, Y409A, Y422A, T423A, E461A, and N462A), and eight in mutant 2 (W374A, N405A, Y409A, S413A,

T414A, Y415A, E461A, and N462A). Both mutants bound DDX6 less efficiently than wild-type ATXN2 in pulldown assays, suggesting that the targeted residues contribute to the ATXN2–DDX6 interaction (Fig. 1F). Both mutants were also less effective at suppressing DDX6 condensation (Figs. 1G,H). Together, these findings support the AlphaFold-predicted interaction interface and establish that the AD domain of ATXN2 suppresses DDX6 condensation through its interaction with the helicase core.

### ATXN2 limits DDX6 self-association and RNA binding

The AlphaFold-predicted ATXN2-binding interface extends across both RecA domains of DDX6, close to sites involved in RNA binding and ATP hydrolysis. Given that RNA binding promotes condensation of the yeast ortholog Dhh1, whereas Not1-stimulated ATPase activity favors disassembly (Mugler et al, 2016; Hondele et al, 2019), we investigated whether ATXN2 modulates these biochemical activities of DDX6.

We first examined the effect of ATXN2 on DDX6–RNA binding using fluorescence anisotropy with a fluorescently labeled U_18_ RNA oligonucleotide. DDX6 bound RNA with apparent dissociation constants (K_d_) of 18.7 µM in the absence of ATP and 7.5 µM in its presence (Fig. 2A). Addition of 20 µM ATXN2^350-477^ shifted both binding curves toward higher DDX6 concentrations, consistent with reduced apparent RNA-binding affinity (Fig. 2A). Structural superposition of the AlphaFold-predicted ATXN2–DDX6 complex with the crystal structure of the RNA-bound DEAD-box ATPase Vasa (PDB: 2DB3; (Sengoku et al, 2006)) suggested a possible molecular explanation: ATXN2 may sterically interfere with RNA binding to the helicase core (Fig. EV2A).

**Figure 2.**
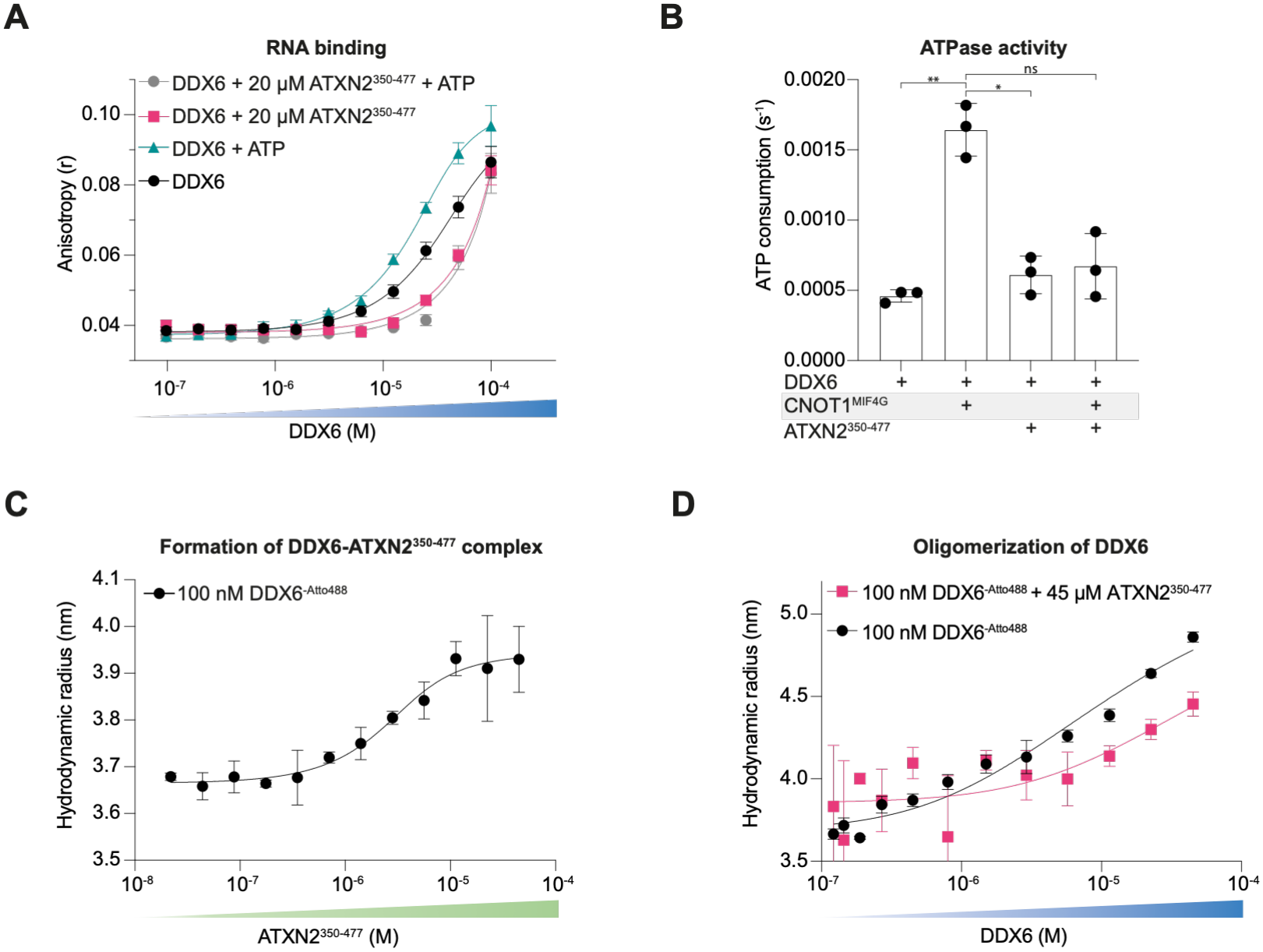
ATXN2 modulates DDX6 RNA binding and oligomerization without affecting basal ATPase activity. (A) Fluorescence anisotropy measurements of DDX6 binding to 18-nt poly(U) RNA in the absence or presence of 20 µM ATXN2^350–477^ and/or 2.5 mM ATP. Data represent mean ± SD; N = 3. (B) ATPase activity of 3 µM DDX6 in the absence or presence of 6 µM CNOT1^MIF4G^, ATXN2^350–477^, or both. Data represent mean ± SD; N = 3. Statistical significance was determined using a one-way repeated-measures ANOVA with Geisser–Greenhouse correction, followed by Šídák’s multiple comparisons test. P ≤ 0.05 (*), P ≤ 0.01 (**); ns, not significant. (C) Flow-induced dispersion analysis (FIDA) of fluorescently ATTO488-labeled DDX6 (100 nM) titrated with increasing concentrations of ATXN2^350–477^ shows a binding curve with an apparent Kd of ∼1.5 µM. Data represent mean ± SD; n ≥ 2. (D) FIDA measurements of the apparent hydrodynamic radius of ATTO488 labeled DDX6 (100 nM) at increasing concentrations of unlabeled DDX6, in the absence or presence of 45 µM ATXN2^350–477^. Data represent mean ± SD; n = 3.

Because ATPase activation promotes Dhh1 and DDX6 condensate disassembly (Mugler et al, 2016; Hondele et al, 2019), ATXN2 could potentially suppress DDX6 condensation by stimulating ATP hydrolysis. We therefore examined whether ATXN2 influences DDX6 ATPase activity. Basal ATPase activity of DDX6 alone was low but was stimulated by the MIF4G domain of CNOT1, as previously reported (Mathys et al, 2014). Addition of ATXN2^350-477^, encompassing the AD domain, did not affect basal ATPase activity but reduced CNOT1-stimulated activity (Fig. 2B). Since CNOT1-stimulated ATP hydrolysis requires RNA binding (Mathys et al, 2014), this inhibition may follow from the reduced RNA-binding affinity of DDX6 in the presence of ATXN2. In sum, ATXN2 does not appear to suppress condensation by stimulating DDX6 ATPase activity.

Self-association contributes to condensation of several DEAD-box helicases (Elbaum-Garfinkle et al, 2015; Nott et al, 2015; Hondele et al, 2019; Iserman et al, 2020). We therefore examined whether ATXN2 also affects DDX6 self-association using flow-induced dispersion analysis (FIDA), which measures the apparent hydrodynamic radius of fluorescently labeled molecules. As a control, we first titrated ATXN2^350-477^ into fluorescently labeled DDX6. This resulted in an increase in hydrodynamic radius from approximately 3.7 to 3.9 nm with an apparent Kd of ∼1.5 µM, consistent with formation of a stoichiometric ATXN2^350-477^–DDX6 complex (Fig. 2C). Titration of unlabeled DDX6 into fluorescently labeled DDX6 increased the apparent hydrodynamic radius from approximately 3.7 to 4.9 nm, consistent with DDX6 self-association and oligomer formation (Fig. 2D).

To determine whether ATXN2 influences DDX6 self-association, we repeated the DDX6 titration in the presence of 45 µM ATXN2^350-477^, such that ATXN2 was in excess at low DDX6 (122 nM) and equimolar at the highest concentration. At low DDX6 concentrations, the apparent hydrodynamic radius was increased compared with DDX6 alone, consistent with formation of an ATXN2–DDX6 complex. The apparent hydrodynamic radius increased with DDX6 concentration but reached only approximately 4.4 nm, compared with 4.9 nm in the absence of ATXN2 (Fig. 2D). This intermediate radius is consistent with the coexistence of ATXN2–DDX6 complexes and self-associated DDX6 oligomers, rather than indicating the formation of larger ATXN2-bound DDX6 oligomers. These observations suggest that ATXN2 preferentially binds monomeric DDX6, thereby limiting, but not abolishing, DDX6 self-association (Fig. 2D).

Together, these findings suggest that ATXN2 suppresses DDX6 condensation by limiting RNA binding and self-association.

### ATXN2 engages a shared DDX6 interaction surface and competes with EDC3

ATXN2 may also influence P-body formation by competing with proteins that promote P-body assembly. Structural comparison of the AlphaFold-predicted ATXN2–DDX6 complex with structures of DDX6 or its yeast ortholog Dhh1 bound to other interaction partners revealed that the predicted ATXN2-binding surface on the C-terminal RecA domain overlaps with binding sites for several P-body assembly-promoting factors, including EDC3, LSM14A, 4E-T, and yeast Pat1 (Figs. 3A and EV3A,B) (PDBs: 2WAY, 6F9S, 5ANR and 4BRW) (Tritschler et al, 2009; Sharif et al, 2013; Ozgur et al, 2015; Brandmann et al, 2018). Notably, the predicted contacts at this shared DDX6 surface involve ATXN2 residues 350–387. This region is absent from ATXN2^388–470^, which retains DDX6-binding capacity but has little effect on condensation, suggesting that interactions involving ATXN2 residues 350-387 contribute to suppression of DDX6 condensation (Fig. 1D,E). Beyond limiting RNA binding and self-association, ATXN2 may thus suppress condensation by competing with P-body assembly-promoting factors for a shared DDX6 interaction surface.

**Figure 3.**
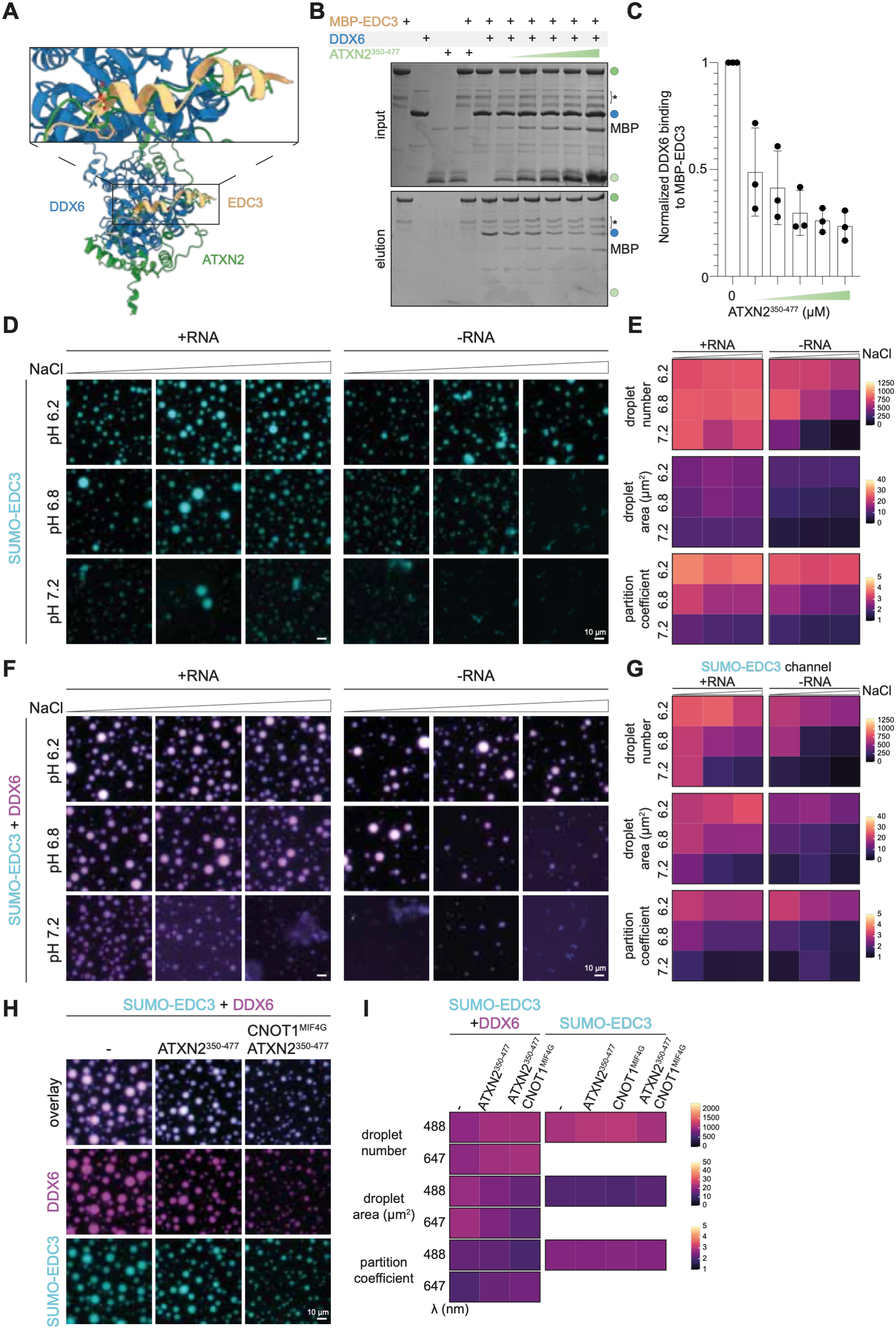
EDC3 competes with ATXN2 for DDX6 binding and protects DDX6 condensates from ATXN2-mediated suppression. (A) Structural overlay of the AlphaFold-predicted ATXN2–DDX6 complex with the crystal structure of the EDC3–DDX6 complex (PDB: 2WAY), highlighting overlapping binding interfaces for ATXN2 (green) and EDC3 (yellow) on DDX6 (blue). (B) MBP pulldown assays of MBP-EDC3 and DDX6 in the presence of increasing concentrations of ATXN2^350-477^. Representative input and elution fractions are shown. (*) indicates impurities from the EDC3 purification, the circles on the right indicate 10-80 µM ATXN2^350-477^(green) or 10 µM MBP-EDC3(yellow) or 10 µM DDX6 (blue). N = 3. (C) Quantification of DDX6 binding to MBP-EDC3 under the conditions shown in (B), normalized to the condition without ATXN2^350-477^ (0 µM), with a tested range of 10-80 µM ATXN2^350-477^. Data represent mean ± SD; N = 3. (D) Representative fluorescence microscopy images of condensates formed in vitro using 7.5 µM SUMO-EDC3 unlabeled + 1% ATTO488 labeled SUMO-EDC3 spike-in at pH 6.2, 6.8, and 7.2 and increasing NaCl concentrations (50, 100, and 150 mM), in the presence or absence of poly(U) RNA. Scale bar: 10 µm. N = 3. (E) Quantification of condensate number, area, and partition coefficient under the conditions shown in (D). N = 3. (F) Representative fluorescence microscopy images of condensates formed in vitro using 7.5 µM SUMO-EDC3 (unlabeled + 1% ATTO488 labeled SUMO-EDC3 spike-in) and 7.5 µM DDX6 (untagged + 1% DY-647-P1 labeled DDX6 spike-in) at pH 6.2, 6.8, and 7.2 and increasing NaCl concentrations (50, 100, and 150 mM), in the presence or absence of poly(U) RNA. Individual fluorescence channels are shown in Fig. EV3E. Scale bar = 10 µm. N = 3. (G) Quantification of condensate number, area, and partition coefficient under the conditions shown in (F), using SUMO-EDC3 channel (488 nm) and Fig. EV3F using DDX6 channel (647 nm). N = 3. (H) In vitro co-condensation assays with 7.5 µM SUMO-EDC3 (unlabeled + 1% ATTO488 labeled SUMO-EDC3 spike-in) and 7.5 µM DDX6 (untagged + 1% DY-647-P1 labeled DDX6 spike-in) at pH 6.2 and 100 mM NaCl in the absence or presence of 7.5 µM ATXN2^350–477^, with or without 7.5 µM CNOT1^MIF4G^. Scale bar = 10 µm. N = 3. (I) Quantification of condensate number, area, and partition coefficient under the conditions shown in (H) and Fig. EV3G using SUMO-EDC3 channel (488nm) and DDX6 channel (647nm). N = 3.

We focused on EDC3, a well-characterized P-body protein (Decker et al, 2007; Tishinov & Spang, 2021; Bearss et al, 2021). In competition pulldown assays using recombinant proteins, increasing concentrations of ATXN2^350-477^ progressively reduced the coprecipitation of DDX6 with immobilized MBP–EDC3 (Figs. 3B,C), supporting direct competition between ATXN2 and EDC3 for DDX6 binding.

### DDX6–EDC3 co-condensates are less sensitive to ATXN2-mediated suppression

Competition between ATXN2 and EDC3 for DDX6 binding raises the question of whether the balance between assembly-promoting and assembly-inhibiting regulators tunes DDX6 condensation. We therefore examined whether EDC3 modulates the sensitivity of DDX6 condensates to ATXN2. EDC3 has previously been shown to form condensates in vitro (Damman et al, 2019) (Figs 3D,E). When EDC3 and DDX6 were mixed, both proteins partitioned into shared condensates in a wider range of conditions than DDX6 alone (Figs. 3F,G and EV3C-F). Moreover, in the absence of RNA, these shared condensates were more spherical than SUMO–EDC3 assemblies alone (Figs 3D,E). Thus, DDX6 and EDC3 co-condense, and their association influences the morphology of the resulting assemblies.

We next examined whether ATXN2^350-477^ also suppresses formation of EDC3-DDX6 co-condensates. In contrast to its pronounced effect on DDX6-only condensates, ATXN2 caused only a modest reduction in the size of DDX6-EDC3 co-condensates, and had little effect on the partition coefficient of either protein (Figs. 3H,I). Thus, EDC3-containing condensates were less sensitive to ATXN2-mediated suppression than condensates formed by DDX6 alone. The combined addition of ATXN2 and CNOT1 reduced the size of these assemblies, but neither ATXN2 nor CNOT1 substantially affected EDC3-only condensates under the conditions tested (Figs. 3I and EV3G), suggesting that their residual effects on the mixed assemblies primarily reflect modulation of DDX6 condensation. Consistent with an important contribution of the ATXN2–DDX6 interaction, neither of the two ATXN2 interface mutants strongly affected DDX6–EDC3 co-condensation (Fig. 4A, B).

**Figure 4.**
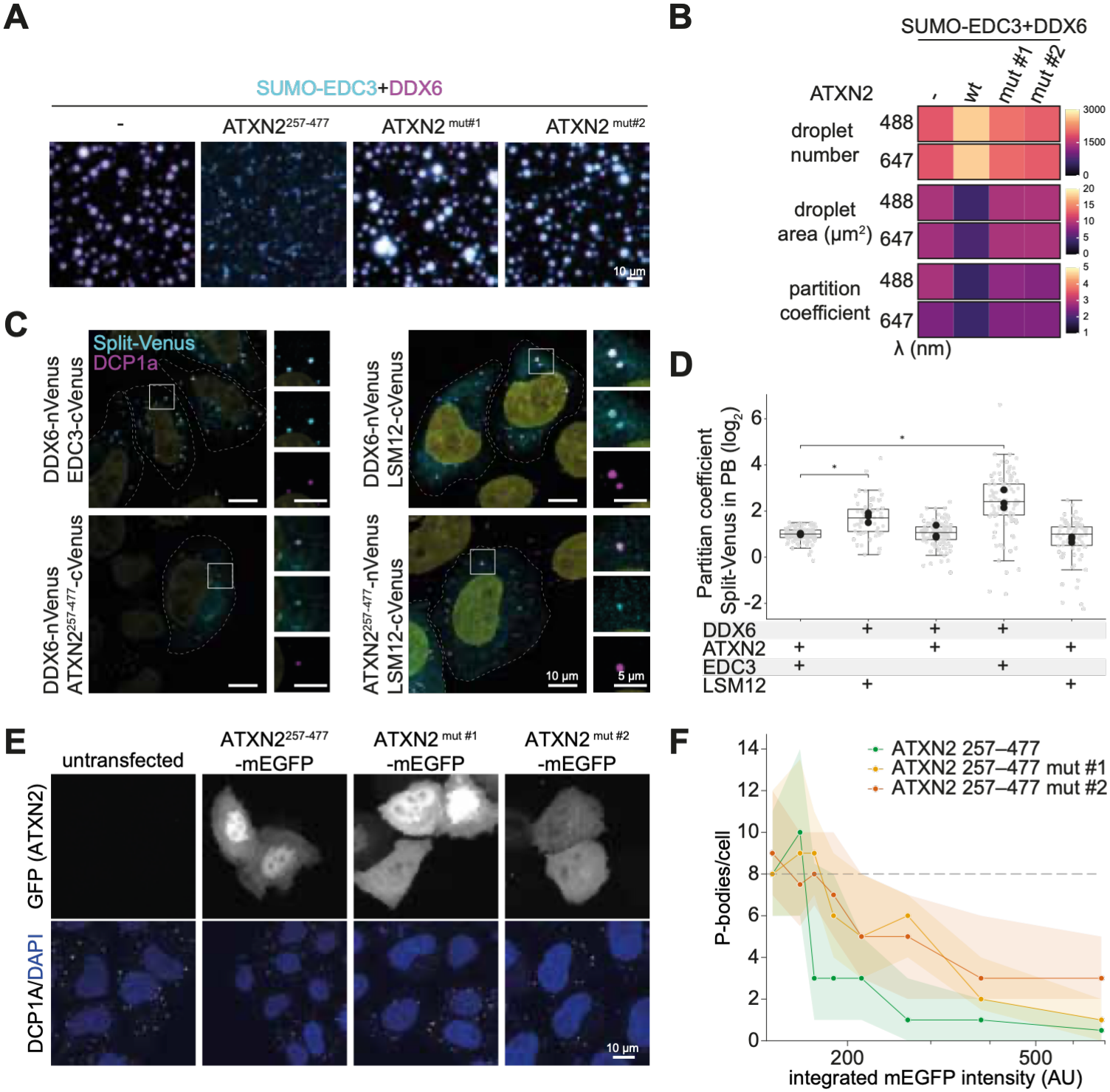
ATXN2–DDX6 interactions regulate DDX6–EDC3 co-condensation and P-body organization. (A) Representative fluorescence microscopy images of SUMO-EDC3–DDX6 co-condensates formed in vitro in the absence or presence of WT ATXN2^257–477^, mutant #1, or mutant #2. WT ATXN2^257–477^ moderately reduces co-condensation, whereas both interface mutants show no clear effect on condensate formation. Scale bar, 10 µm. N = 3. (B) Quantification of condensate number, area, and partition coefficient under the conditions shown in (A), based on the SUMO-EDC3 (488 nm) and DDX6 (647 nm) fluorescence channels. N = 3. (C) Representative fluorescence microscopy images of bimolecular fluorescence complementation (BiFC) assays between Venus fragment-tagged DDX6 and the indicated interaction partners (EDC3, ATXN2^257–477^, or LSM12), together with the P-body marker DCP1A. Magnified views of the boxed regions are shown alongside the corresponding images. Scale bars, 10 µm (main images) and 5 µm (magnified views), negative control is shown in Fig. EV4B. N = 3. (D) Quantification of split-Venus fluorescence enrichment in DCP1A-positive P-bodies relative to the surrounding cytoplasm under the conditions shown in (C) and Fig. EV4B. Partition coefficients are presented on a log₂ scale. cells > 60, pvalue (*) < 0.05, N = 3. (E) Representative fluorescence microscopy images of untransfected HeLa cells and cells expressing mEGFP-tagged WT ATXN2^257–477^, mutant #1, or mutant #2. P-bodies were visualized using DCP1A, and nuclei were counterstained with DAPI. Scale bar 10 µm. cells > 250, N = 4. (F) Quantification of P-body abundance under the conditions shown in (E), with P-body counts plotted as a function of integrated mEGFP fluorescence intensity for each ATXN2^257-477^ construct.

Together, these findings support a model in which EDC3 and ATXN2 compete for a shared binding surface on DDX6 but exert opposing effects on its condensation: EDC3 favors the incorporation of DDX6 into a multivalent interaction network, whereas ATXN2 shifts the balance toward DDX6 solubilization.

### The ATXN2–DDX6 interaction contributes to P-body regulation in cells

These opposing effects on DDX6 condensation raise the possibility that DDX6-EDC3 and DDX6-ATXN2 complexes partition differently between P-bodies and the surrounding cytoplasm. As overexpression of the LSm and AD domains of ATXN2 has been reported to reduce P-body formation (Nonhoff et al, 2007), we focused on ATXN2^257-477^, which encompasses both domains. To determine whether ATXN2- and EDC3-associated DDX6 differ in their subcellular localization, we used bimolecular fluorescence complementation (BiFC). Complementary fragments of Venus were fused to DDX6 and either ATXN2^257-477^ or EDC3, allowing us to visualize where the respective protein pairs come into close proximity in cells.

Consistent with their interactions in vitro, both the DDX6–ATXN2^257-477^ and DDX6–EDC3 pairs showed robust fluorescence complementation (Fig. 4C). However, their subcellular distributions differed markedly: whereas DDX6–EDC3 fluorescence was strongly enriched in DCP1A-positive P-bodies, DDX6–ATXN2 fluorescence was largely dispersed throughout the cytoplasm and only weakly enriched in P-bodies, with P-body partition coefficients comparable to those of the negative control (Figs. 4C,D). Cells with strong DDX6–ATXN2 fluorescence complementation also appeared to contain fewer P-bodies (Fig. EV4B). To assess how consistently enrichment was observed across individual P-bodies, we determined the proportion of P-bodies with a partition coefficient above the negative control mean. This proportion was lower for DDX6–ATXN2 than for DDX6–EDC3 complexes (Fig. EV4C). No fluorescence complementation above background was observed between ATXN2 and EDC3 (Fig. EV4B), supporting the specificity of the observed BiFC signals. Together, these findings suggest that the partitioning of DDX6 into P-bodies depends on its interaction partner, consistent with the opposing effects of ATXN2 and EDC3 on DDX6 condensation in vitro.

To investigate whether the ATXN2–DDX6 interaction is important for P-body disruption in cells, we compared wild-type ATXN2^257–477^–mEGFP with the two interface mutants that exhibit reduced DDX6 binding and diminished suppression of DDX6 condensation in vitro (Figs. 1F-H). Increasing expression of wild-type ATXN2^257–477^ progressively reduced P-body numbers in HeLa cells (Figs. 4E,F and EV4D, E). Both interface mutants retained the ability to reduce P-body numbers, albeit with significantly lower efficacy than wild-type ATXN2 at intermediate and high expression levels (Fig. EV4D). Furthermore, increasing expression of wild-type ATXN2 reduced P-body area more strongly than expression of either interface mutant (Fig. EV4E). Thus, weakening the ATXN2–DDX6 interaction attenuates, but does not abolish, ATXN2-mediated P-body disruption in cells. Together with our biochemical findings, these results support a model in which ATXN2 regulates P-body organization through its interaction with DDX6.

### ATXN2 and DDX6 form a larger protein complex with LSM12

To further characterize the molecular context of the ATXN2–DDX6 interaction, we investigated whether ATXN2 and DDX6 form a complex with additional proteins. To identify potential additional partners, we combined BioPlex interaction data of DDX6 and ATXN2 (Huttlin et al, 2021) and performed AlphaFold-based structural predictions of the potential complexes, which identified LSM12, MCRIP1, and MCRIP2 as candidates of a broader ATXN2–DDX6 interaction network (Figs. EV5A,B). Analytical size-exclusion chromatography confirmed the formation of a stable ATXN2–DDX6–LSM12 complex (Figs. EV5C). Pulldown assays further demonstrated interaction between LSM12 and MCRIP1 (Figs. EV5D), suggesting that the complex may associate with additional proteins.

We next examined whether these additional proteins also influence P-body organization. Unlike ATXN2, overexpression of LSM12, MCRIP1, or MCRIP2 did not significantly alter P-body number in HeLa cells (Figs. EV5E,F). Split-Venus BiFC analysis revealed significant enrichment of LSM12-DDX6 complexes in P-bodies; LSM12-ATXN2 complexes were also enriched but did not reach statistical significance relative to the control (Figs. 4C, D and EV4C). Together, these findings establish that ATXN2 and DDX6 form a larger protein complex with LSM12, whereas P-body suppression appears specific to ATXN2 among the proteins tested.

## Discussion

Our findings reveal a molecular mechanism by which ATXN2 suppresses DDX6 condensation: binding to the helicase core interferes with RNA binding and self-association, two interactions that promote higher-order assembly. This mechanism differs from Not1-mediated disassembly of condensates formed by Dhh1, the yeast ortholog of DDX6, which depends on ATPase activation (Mugler et al, 2016; Hondele et al, 2019). ATXN2 even attenuates CNOT1-stimulated ATPase activity, potentially as a consequence of reduced RNA binding. Thus, rather than promoting ATPase-dependent disassembly, ATXN2 may favor a DDX6 state with reduced capacity for both condensation and CNOT1-dependent ATPase activation.

Competition between ATXN2 and EDC3 for binding to the C-terminal RecA domain of DDX6 reveals an additional regulatory principle: interactions at a shared protein surface can either promote or suppress condensation. These distinct outcomes may reflect how the two binding partners influence the underlying multivalent interaction network: EDC3 is itself condensation-competent and may provide additional multivalent contacts, whereas ATXN2 reduces DDX6 RNA binding and self-association. Consistent with this model, DDX6–EDC3 co-condensates are substantially less sensitive to ATXN2 than condensates formed by DDX6 alone. EDC3 may counteract ATXN2 either through competition for DDX6 binding or by providing additional interactions that sustain condensation, or both. More broadly, these findings suggest that the consequences of competitive binding depend not only on occupancy of a shared surface, but also on how the interaction partner contributes to the connectivity of the surrounding protein–RNA interaction network (Sanders et al, 2020).

The opposing effects of ATXN2 and EDC3 on DDX6 condensation are also reflected in the localization of their DDX6-associated complexes in cells. DDX6–ATXN2 complexes are largely distributed throughout the cytoplasm, whereas DDX6–EDC3 complexes are enriched in P-bodies, consistent with previous reports of distinct cytoplasmic DDX6 complexes (Ayache et al, 2015; Nonhoff et al, 2007). Moreover, mutations that weaken the ATXN2–DDX6 interaction attenuate ATXN2-mediated P-body suppression, linking the interaction interface characterized in vitro to P-body organization in cells. Since other P-body assembly-promoting factors, including LSM14A and 4E-T, recognize DDX6 surfaces overlapping the ATXN2-binding site, ATXN2 may also compete with these partners in cells (Tritschler et al, 2009; Sharif et al, 2013; Ozgur et al, 2015; Brandmann et al, 2018). However, ATXN2 depletion does not substantially alter P-body abundance under basal conditions (Nonhoff et al, 2007; Kaehler et al, 2012; Ayache et al, 2015). Together, these observations suggest that ATXN2 modulates P-body organization depending on its abundance and availability relative to DDX6 and other assembly-promoting factors, rather than being required for basal P-body maintenance.

Beyond regulating condensation, ATXN2 may also influence the association of DDX6 with functionally distinct cytoplasmic complexes. We reconstituted a stable ATXN2–DDX6–LSM12 complex, demonstrating that DDX6 and LSM12 can associate simultaneously with ATXN2. This gives biochemical support to previous work in Drosophila implicating LSM12 and ME31B/DDX6 in distinct modes of ATXN2-dependent post-transcriptional regulation (Lee et al, 2017). Additional interactions involving MCRIP1 and potentially MCRIP2 suggest a broader protein network, although their functional contributions remain unresolved. ATXN2 may thus influence not only whether DDX6 incorporates into P-bodies, but also which alternative regulatory complexes it associates with. Whether these complexes engage distinct RNA populations, thereby linking DDX6 assembly state to selective mRNA regulation, remains an important question.

Changes in ATXN2 abundance or assembly state may also perturb DDX6 regulation in neurodegenerative disease. ATXN2 immunoreactivity increases with age in human Purkinje cells and is elevated in SCA2 brain tissue (Huynh et al, 1999). Moreover, polyQ-expanded ATXN2 can sequester DDX6 into pathological assemblies and disrupt P-body homeostasis (Wang et al, 2024). Our findings suggest that altered ATXN2 abundance, localization, or assembly state caused by pathological aggregation could affect the availability of DDX6 for its normal regulatory partners, thereby perturbing cytoplasmic mRNP processing. Whether pathological ATXN2 variants interfere with DDX6 through the interaction interface or through additional aggregation-dependent mechanisms remains an important open question.

## Methods

### AlphaFold modeling

Protein structure predictions were generated using AlphaFold-Multimer via ColabFold (Jumper et al, 2021; Evans et al, 2022; Mirdita et al, 2022) with a single random seed, producing five models per prediction. The model with the highest combined ipTM and pTM ranking score was selected as the representative model. Structural models were visualized using UCSF ChimeraX (v1.11) (Meng et al, 2023), which was also used to generate predicted aligned error (PAE) plots and to superimpose predicted models with published crystal structures of DDX6–EDC3 (PDB: 2WAY (Tritschler et al, 2009)), DDX6–LSM14A (PDB: 6F9S (Brandmann et al, 2018)), DDX6–4E-T (PDB: 5ANR (Ozgur et al, 2015)), and RNA-bound Vasa (PDB: 2DB3 (Sengoku et al, 2006)). Structural representations focus on the predicted interaction interfaces, with intrinsically disordered regions (IDRs) of DDX6 and ATXN2 omitted for clarity, except in Fig. 1A. Protein domain schematics were generated based on the predicted interaction interfaces. Structural models, corresponding input sequences, and prediction confidence metrics (pLDDT, PAE, and ipTM) are deposited in ModelArchive (Tauriello et al, 2025).

### Protein expression and purification

All recombinant proteins were expressed from pETMCN vectors listed in Table S1 in E. coli Lemo21(DE3) cells, except ATXN2, which was expressed in LOBSTR(DE3) cells. Precultures were grown overnight at 37 °C in terrific broth (TB) supplemented with kanamycin, chloramphenicol and 1% glucose. Expression cultures were grown at 37 °C to an OD_₆₀₀_ of 0.5–0.9 (1.0 for DDX6) before induction with IPTG and incubation overnight at 19 °C. Cells were harvested by centrifugation and stored frozen.

Bacterial pellets were resuspended in lysis buffer (25 mM potassium phosphate, pH 7.5, 500 mM NaCl, and 10% (w/v) glycerol containing DNAse I, RNAse A and protease inhibitors) and lysed by pressure homogenization (EmulsiFlex, Avestin). Lysates were supplemented with 25 mM imidazole, clarified by centrifugation (70,000 × g, 1 h, 4 °C), and filtered through a 0.45 µm filter. Proteins were purified by immobilized metal affinity chromatography (IMAC) using Ni Sepharose High Performance resin (Cytiva), washed with wash buffer, lysis buffer without DNAse I/RNAse A and protease inhibitor, containing 40 mM imidazole, and eluted with 500 mM imidazole.

Proteins retaining their MBP or SUMO-TS tags were directly subjected to size-exclusion chromatography (SEC). For tag removal, proteins were cleaved with HRV-3C protease overnight at 4 °C or, for DDX6, for 3 h at room temperature while dialyzing against SEC buffer (25 mM potassium phosphate, pH 7.5, 500 mM NaCl, 10% (w/v) glycerol, and 0.5 mM β-mercaptoethanol) supplemented with 40 mM imidazole, followed by reverse IMAC. SEC was performed using a HiLoad 16/600 Superdex 200 pg or, for truncated ATXN2, a HiLoad 16/600 Superdex 75 pg column (Cytiva), equilibrated in SEC buffer.

ATXN2 constructs used for ATPase or RNA binding assays were dialyzed and cleaved against an SEC buffer containing 150 mM NaCl. Samples were subsequently diluted to 75 mM NaCl and purified by anion-exchange chromatography using a Mono Q 10/100 GL column (Cytiva) and an increasing NaCl gradient, followed by SEC in standard SEC buffer.

Protein purity was assessed by SDS–PAGE. Proteins were concentrated using Amicon Ultra centrifugal filters (Millipore), and concentrations were determined from absorbance at 280 nm using a NanoDrop spectrophotometer and calculated extinction coefficients. Purified proteins were snap-frozen and stored at −75 °C.

### MBP pulldown assays using recombinant proteins

MBP pulldown assays were performed as previously described (Overwijn et al, 2026), with minor modifications. Recombinant MBP-tagged proteins and their respective binding partners were diluted in a pulldown buffer (PBS supplemented with 1 mM MgCl₂ and 0.1% Tween-20). Unless stated otherwise, proteins were mixed at equimolar concentrations of 10 µM each in a total volume of 120 µL. Of this mixture, 20 µL was retained as input, and the remaining 100 µL was incubated with 15 µL of amylose resin slurry (New England Biolabs, E8021L), pre-equilibrated in pulldown buffer. Samples were incubated for 1–2 h at 4 °C under gentle rotation. The resin was collected by centrifugation at 800 × g for 2 min and washed three times with 1 mL of pulldown buffer, using the same centrifugation conditions after each wash. Bound proteins were eluted by incubating the resin with 50 µL of pulldown buffer supplemented with 10 mM maltose for 15 min at 4 °C. Following centrifugation at 800 × g for 2 min, the supernatant containing the eluted proteins was collected. Aliquots of the input and elution fractions were analyzed by SDS–PAGE and visualized by Coomassie staining.

For competition pulldown assays, MBP-tagged EDC3 and DDX6 were mixed at final concentrations of 10 µM each in the absence or presence of increasing concentrations of ATXN2350–477, ranging from 10 to 80 µM, corresponding to ATXN2:DDX6 molar ratios of 1:1 to 8:1. Pulldown assays were subsequently performed as described above.

For quantitative analysis of competition pulldown assays, band intensities of DDX6 and the corresponding MBP-tagged bait in the elution fractions were quantified using Fiji. Following background subtraction, DDX6 band intensities were normalized to the corresponding MBP-tagged bait band intensities within each lane to account for differences in bait recovery. The resulting ratios were further normalized to the condition lacking ATXN2, which was set to 1 for each independent experiment. Quantification was performed for three independent experiments, and data were plotted using GraphPad Prism (v11).

### Condensation assays

In vitro condensation assays were performed as previously described (Dörner et al, 2025) using 384-well black, optically clear, flat-bottom, ultra-low-attachment-coated PhenoPlates (Revvity, 6057800). For visualization, fluorescently labeled DDX6 (DY-647-P1) and/or SUMO-EDC3 (ATTO488), using NHS labeling, were included at 1% of the respective total protein concentration. Proteins were labeled according to the manufacturer’s instructions at pH 6.5 to favor N-terminal labeling.

Proteins were diluted in storage buffer and mixed at 10x their final concentrations before being transferred to a corner of each well and diluted tenfold with condensation master mix. Final protein concentrations were 7.5 µM. Unless stated otherwise, the final assay buffer contained 25 mM phosphate buffer (pH 6.2), 0.5 mg/mL BSA, 100 mM NaCl, 0.05 mg/mL poly(U) (Sigma), 0.5 mM ATP, 2 mM MgCl₂, and 0.5 mM DTT. Plates were briefly centrifuged (100 × g, 30 s) prior to imaging after 30 min of incubation.

Reaction assembly and image acquisition were coordinated using the JOBS automation system integrated into Nikon NIS-Elements software to maintain consistent incubation times across conditions. Images were acquired using a Nikon Ti2 widefield microscope equipped with a 40x Plan Apo Lambda air objective (NA 0.95), a Lumencor SPECTRA light source, and a Hamamatsu ORCA-Fusion CMOS camera. Images were acquired in the DIC, 488 nm, and 640 nm channels, as appropriate. Three or four fields of view per well were acquired for each of three independent replicates. Illumination intensity and exposure times were kept constant across conditions and replicates. Representative images were prepared using OMERO.

Condensate segmentation and quantitative image analysis were performed as previously described (Dörner et al, 2025) using CellProfiler (v4.2.6). Condensate number per 0.1 mm², condensate area, and apparent partition coefficients were quantified and plotted using RStudio.

### Fluorescence anisotropy based RNA-binding assay

RNA binding was assessed by fluorescence anisotropy using an 18-nucleotide poly(U) RNA probe labeled at the 3′ end with 6-FAM (Sigma). A 2× assay master mix containing 80 mM Tris-HCl (pH 7.5), 300 mM NaCl, 4 mM MgCl₂, 1 mM DTT, 20% (v/v) glycerol, and 50 nM fluorescent RNA probe with or without 5 mM ATP was mixed with an equal volume of protein solution, yielding a final probe concentration of 25 nM.

DDX6 was titrated in twofold serial dilutions ranging from 97.7 nM to 100 µM in the absence or presence of 20 µM ATXN2. RNA binding by ATXN2 alone was assessed separately. Samples were prepared in black, flat-bottom 384-well plates in a final reaction volume of 20 µL and incubated for at least 30 min at 25 °C. Fluorescence anisotropy was measured at 25 °C using a Spark multimode plate reader (Tecan).

Raw fluorescence anisotropy values from independent experiments were processed using Microsoft Excel and fitted by nonlinear regression in GraphPad Prism (v11) using a quadratic equilibrium binding model accounting for ligand depletion and binding stoichiometry.

### ATPase assay

ATPase activity of human DDX6 and its modulation by ATXN2 and CNOT1 were measured using an indirect NADH-coupled assay as described previously (Montpetit et al, 2011, 2012). Reactions contained DDX6 (3 µM), CNOT1 (6 µM), ATXN2 (6 µM), and poly(U) RNA (0.1 mg mL⁻¹), as indicated.

Two 2x master mixes were prepared to enable synchronized reaction initiation. Master mix A contained proteins, BSA, glycerol, and poly(U) RNA where indicated, whereas master mix B contained ATP, DTT, phosphoenolpyruvate (PEP), NADH, and pyruvate kinase/lactate dehydrogenase (PK/LDH) in ATPase buffer. Equal volumes of the prewarmed master mixes were combined in 384-well plates (Corning), yielding final assay conditions of 30 mM HEPES-NaOH (pH 7.5), 100 mM NaCl, 2 mM MgCl₂, 10% (w/v) glycerol, 0.33 mg mL⁻¹ BSA, 2.5 mM ATP, 10 mM DTT, 6 mM PEP, 1.2 mM NADH, and 11–25 U mL⁻¹ PK/LDH. Reactions additionally contained 0.75 mM Ap5A to inhibit adenylate kinase activity. All reactions were performed three times in technical duplicates.

ATP consumption was monitored indirectly by recording NADH absorbance at 340 nm at 1-min intervals for approximately 2 h at 37 °C using a Spark multimode plate reader (Tecan). Pathlength-corrected absorbance values were converted to NADH concentrations using the Beer–Lambert law (ε₃₄₀ = 6220 M⁻¹ cm⁻¹). Reaction rates were determined by linear regression of the NADH concentration traces, excluding the first 30 min of each reaction. All technical replicates were included in the analysis.

Background rates measured in buffer-only controls were subtracted from the corresponding samples. To account for potential ATPase activity originating from copurifying contaminants, background-corrected rates measured for CNOT1 and ATXN2 alone were additionally subtracted from the corresponding DDX6-containing reactions. Corrected ATP consumption rates were normalized to the DDX6 concentration and expressed in s⁻¹. Three independent experiments were analyzed, with technical replicates averaged within each experiment.

### Flow-induced dispersion analysis (FIDA)

Flow-induced dispersion analysis (FIDA) was performed using a Fida Neo instrument equipped with a 480 D fluorescence detector and a standard uncoated capillary (75 µm inner diameter; Fidabio, 100-001). Measurements were performed in condensation buffer lacking BSA, RNA, and ATP (25 mM phosphate buffer, pH 6.2, 100 mM NaCl, 0.5 mM MgCl₂, and 0.5 mM DTT). To assess ATXN2–DDX6 complex formation, ATTO488-labeled DDX6 (100 nM) was mixed with increasing concentrations of ATXN2(350–477) ranging from 0.021 to 45 µM. To assess DDX6 self-association, unlabeled DDX6 was titrated against 100 nM ATTO488-labeled DDX6, yielding total DDX6 concentrations ranging from 0.122 to 45.1 µM, in the absence or presence of 45 µM ATXN2(350–477). Samples were prepared simultaneously and incubated for at least 30 min prior to injection. Measurements were performed at 25 °C in technical triplicate.

Prior to each measurement, the capillary was sequentially washed with water, 0.1% phosphoric acid, and water for 30, 45, and 30 s, respectively, and equilibrated with assay buffer for 45 s. All washing and equilibration steps were performed at 3500 mbar. The capillary was filled with analyte solution at 3500 mbar for 30 s, followed by injection of the fluorescent indicator at 50 mbar for 10 s. Mobilization and fluorescence detection were performed at 400 mbar for 200 s using Fida Neo software (v3.0.2).

Raw fluorescence dispersion profiles were processed using custom Python scripts, including spike removal, Savitzky–Golay smoothing, and baseline subtraction. Apparent hydrodynamic radii (Rₕ) were determined by fitting the dispersion profiles with a double-Gaussian model with a shared retention time, with the hydrodynamic radius of the second component fixed at 0.8 nm to account for residual free dye. Sample-dependent differences in viscosity were corrected for using the retention times. Three individual technical replicates from the ATXN2–DDX6 binding assay (at 1.4, 2.81, and 45 µM ATXN2) were excluded following visual inspection of the fluorescence dispersion profiles due to signal artifacts that interfered with reliable determination of hydrodynamic radii. All measurements from the DDX6 self-association assay in the absence of ATXN2 were retained. Binding curves were fitted by nonlinear regression using GraphPad Prism (v11). ATXN2–DDX6 binding was fitted using a one-site binding model, whereas DDX6 self-association was fitted using a custom monomer–dimer equilibrium model in which the apparent hydrodynamic radius was calculated as the fluorescence-weighted harmonic mean of the monomeric and dimeric hydrodynamic radii.

### Cell culture and transient transfection

HeLa and HeLa Flp-In T-REx cells (Kaiser et al, 2008) were maintained in DMEM supplemented with 10% fetal calf serum and penicillin–streptomycin at 37 °C in a humidified atmosphere containing 5% CO₂. HeLa Flp-In T-REx cells were used for doxycycline-inducible protein expression. All experiments were performed using transiently transfected constructs without Flp-In-mediated recombination.

Cells were seeded on glass coverslips and transfected with the respective constructs (Table S1) according to the manufacturers’ instructions. ATXN2 constructs were transfected using FuGENE, whereas split-Venus, MCRIP1-GFP, MCRIP2-GFP, and HA-LSM12 constructs were transfected using Lipofectamine 3000 (Invitrogen). For P-body immunofluorescence experiments using inducible constructs, protein expression was induced with doxycycline for 48 h prior to fixation. ATXN2(257–477)-mEGFP and its corresponding point mutants were expressed in HeLa cells lacking the Flp-In T-REx system and fixed 48 h post-transfection.

### Split-Venus bimolecular fluorescence complementation (BiFC) assay

HeLa cells containing the Flp-In T-REx system were transiently transfected with split-Venus constructs using 800 ng DNA per plasmid. At 48 h post-transfection, protein expression was induced with doxycycline for 7–8 h to minimize overexpression-associated artifacts. Cells were subsequently fixed and processed for immunofluorescence as described below.

Images were acquired using an Olympus IX83 microscope equipped with a Yokogawa CSU-W1 spinning-disk confocal scan head (50 µm disk) and a UPLX APO 60×/1.42 NA oil-immersion objective.

### Immunofluorescence microscopy

Cells were fixed with 3% paraformaldehyde (PFA) for 15 min at room temperature and permeabilized with 0.1% Triton X-100 in PBS for 10 min. Following PBS washes, cells were blocked in 2% BSA in PBS for at least 30 min and incubated with primary antibodies diluted in blocking buffer for at least 2 h. After washing with PBS, samples were incubated with the appropriate secondary antibodies. All antibodies used in this study are listed in Table S3.

Following additional PBS washes, coverslips were mounted onto glass slides using Vectashield mounting medium containing DAPI. Confocal images of cells expressing ATXN2-GFP, MCRIP1-GFP, MCRIP2-GFP, and HA-LSM12 were acquired using a Nikon Ti2 microscope equipped with a CrEST V3 spinning-disk confocal system and a Nikon Plan-Apochromat Lambda D 60×/1.42 NA oil-immersion objective.

### Image quantification

#### Split-Venus Bimolecular Fluorescence Complementation (BiFC)

Image segmentation and fluorescence intensity measurements were performed using the General Analysis 3 (GA3) module of NIS-Elements (Nikon). Nuclei were segmented by intensity thresholding of the DAPI channel, and nuclear masks were expanded to approximate whole-cell areas. P-bodies (DCP1A) were segmented using an AI-based object segmentation module trained over five iterative training cycles, independently of the split-Venus fluorescence signal, and assigned to their corresponding cells.

Partition coefficients were calculated by dividing the mean split-Venus fluorescence intensity within individual P-bodies by the mean fluorescence intensity in the corresponding cellular region outside all P-bodies. Overall P-body partition coefficients were calculated using the area-weighted mean fluorescence intensity of all P-bodies within each cell relative to the surrounding cellular region.

Individual P-body partition coefficients were averaged per cell, and single-cell measurements were subsequently averaged within each of three independent experiments. Statistical comparisons with the negative control were performed using two-sided paired Student’s t-tests on replicate means.

#### Overexpression of LSM12, MCRIP1 and MCRIP2

Nuclei and P-bodies were segmented using NIS-Elements as described above. Cells were classified as transfected or non-transfected based on the fluorescence intensity associated with expression of the transfected construct. P-bodies were assigned to individual cells, and the number of P-bodies per cell was quantified.

P-body counts were averaged separately for transfected and non-transfected cells within each independent experiment. Statistical comparisons between the two populations were performed using two-sided paired Student’s t-tests on replicate means from two or three independent experiments, as indicated.

#### Overexpression of ATXN2(257–477)-mEGFP mutants

Image quantification was performed in CellProfiler. Nuclei were segmented from the DAPI channel and a whole-cell region was approximated by dilating each nucleus by a fixed margin, and integrated mEGFP intensity was measured within this region per cell. P-bodies were segmented from the DCP1A channel using RobustBackground thresholding. Because each transfected well contained a mixture of transfected and untransfected cells, transfection status was assigned per cell from the integrated mEGFP intensity of the WholeCell region. For each replicate, a transfection threshold was set at the mean + 2 SD of the integrated mEGFP intensity of all cells in that replicate’s untransfected control well; cells above the threshold were classified as transfected. Thresholds were derived per replicate.

Statistical analyses were restricted to transfected cells and performed on four independent biological replicates, with the replicate treated as the unit of replication to avoid pseudoreplication. To assess the dependence of P-body number on expression level, cells were grouped into common integrated-mEGFP intensity bins applied identically to all constructs. Pairwise differences between constructs within an expression window were tested by paired t-test on the per-replicate mean P-body count, uncorrected p-values are reported as such. The untransfected control level was shown as a reference. All p-values are two-sided. Statistics were generated in Python (pandas, SciPy, Matplotlib).

#### AlphaFold screen

Potential proteomic interaction partners of LSM12, ATXN2, DDX6, MCRIP1, and MCRIP2 were obtained from the BioPlex database (Huttlin 2021). The combined list of candidate interactors was screened for interactions with LSM12, ATXN2(1-600), ATXN2(601-1313), and DDX6 using AlphaFold.

Interaction predictions were performed with AlphaFold v2.3 following the AlphaFold-pulldown protocol (Yu et al, 2022). First, multiple sequence alignments (MSAs) were generated for each individual protein. These MSAs were then used as templates to generate paired MSAs for the interacting protein pairs. Structure predictions were performed using a single random seed for each of the five models. MSA generation was carried out on CPUs, while structure predictions were run on GPUs. For each predicted complex, the highest-confidence scores (iPTM, PTM, and pDockQ2) were extracted and used to generate interaction plots.

#### Analytical size-exclusion chromatography

Protein concentrations were determined by measuring absorbance at 280 nm using a NanoDrop spectrophotometer. Proteins were analyzed individually or combined at equimolar ratios (1:1 or 1:1:1), with a final concentration of 100 µM for each protein. Samples were prepared in a 96-well V-bottom plate, adjusted to a final NaCl concentration of 150 mM, and filtered using Spin-X 0.22 µm cellulose acetate spin filters prior to chromatography. Samples were kept cooled in the automated sample loader until injection. Analytical size-exclusion chromatography (SEC) was performed using an Agilent 1100 HPLC system equipped with a Superdex 200 Increase 3.2/300 GL column (Cytiva), equilibrated in PBS supplemented with 0.5 mM β-mercaptoethanol. Complex formation between MBP-ATXN2257-477, DDX6, and LSM12 was assessed by comparing the elution profiles of individual proteins and protein mixtures and by coomassie-stained SDS–PAGE gels.

## Data availability

Imaging data will be deposited in the BioImage Archive (EMBL-EBI). Structural models, corresponding input sequences, and prediction confidence metrics (pLDDT, PAE, and ipTM) are deposited in ModelArchive, accession number pending.

## Author contributions

Conceptualization, D.O., I.S. and M.H.; Methodology, D.O., and I.S.;

Formal analysis, D.O., I.S., K.D. and G.B.;

Investigation, D.O., I.S., K.D., G.B. and N.B.; Resources, D.O., I.S., and N.B.; Visualization, D.O., and I.S.;

Funding acquisition, M.H.; Supervision, M.H.;

Writing -original draft, D.O. and M.H.;

## Acknowledgements

We thank Philippe van der Stappen and Christoph Handschin for critical reading of the manuscript and valuable feedback. We are grateful to the Biophysics Facility at the University of Basel, especially Tim Sharpe and Tobias Mühlethaler, for their excellent technical support. We thank Matthias Zeug, Niko Dietz and Timm Maier from the Maier laboratory for their assistance with analytical size-exclusion chromatography (SEC). M.H. acknowledges funding from the Swiss National Science Foundation (PCEFP3_187052) and the European Research Council (ERC-ST2020 950262). D.O. was supported by a Fellowship from the International PhD Program in Molecular Life Sciences, Biozentrum, University of Basel. M.H. received institutional funds from the Kanton Basel-Stadt and Basel-Land provided to the Biozentrum of the University of Basel.

---

**Figure EV1.**
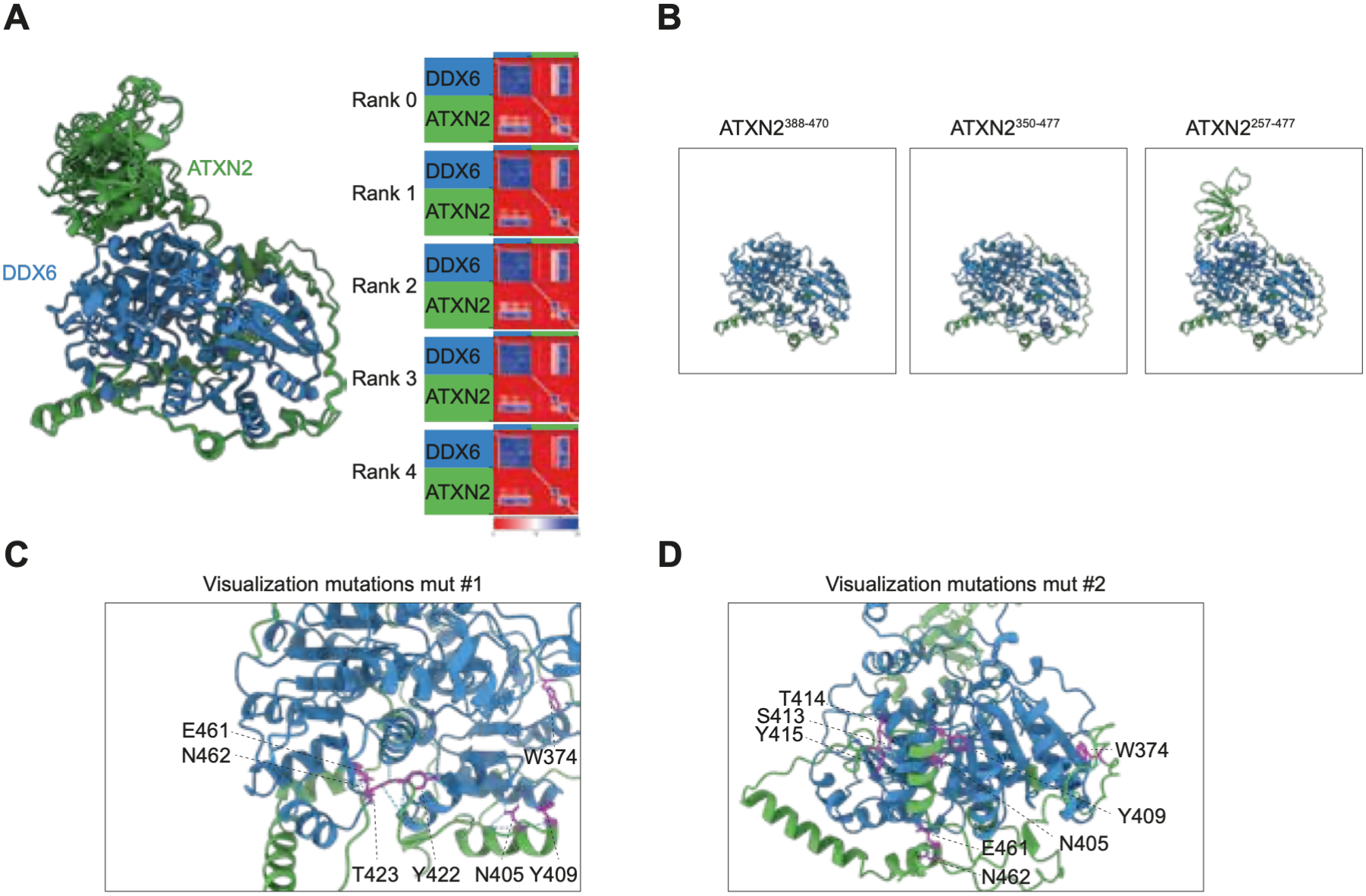
Structural characterization of the predicted ATXN2–DDX6 interaction interface and design of interface mutants. (A) AlphaFold-predicted structural model of the ATXN2–DDX6 complex, with ATXN2 shown in green and DDX6 in blue. Predicted aligned error (PAE) maps for the five ranked models (ranks 0–4) are shown alongside the structural model. (B) AlphaFold-predicted structural models of DDX6 in complex with ATXN2 truncations spanning residues 388–470, 350–477, and 257–477. (C) Close-up view of the predicted ATXN2–DDX6 interaction interface, highlighting in magenta the residues targeted for alanine substitution in ATXN2^257-477^ mutant #1 (W374A, N405A, Y409A, Y422A, T423A, E461A, and N462A). (D) Close-up view of the predicted ATXN2–DDX6 interaction interface, highlighting in magenta the residues targeted for alanine substitution in ATXN2^257-477^ mutant #2 (W374A, N405A, Y409A, S413A, T414A, Y415A, E461A, and N462A).

**Figure EV2.**
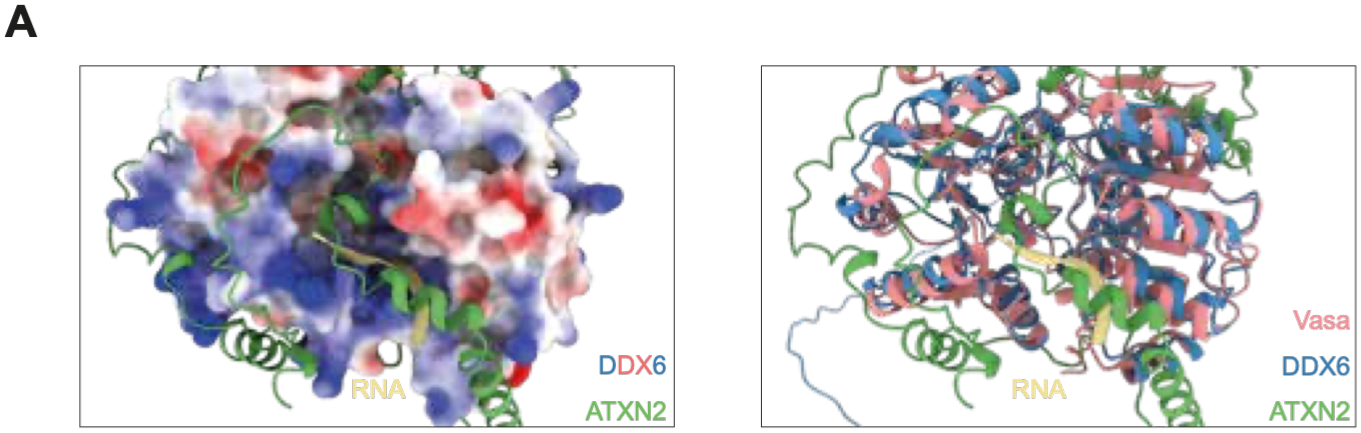
Structural comparison of ATXN2–DDX6 and RNA-bound Vasa complexes. (A) Structural superposition of the AlphaFold-predicted ATXN2^257-477^–DDX6 complex and the crystal structure of RNA-bound Vasa (PDB: 2DB3, (Sengoku et al, 2006)), illustrating the proximity of the predicted ATXN2-binding interface to the putative RNA-binding region of DDX6. Left, electrostatic surface representation of DDX6 with ATXN2 (green) and RNA (yellow). Right, structural superposition of DDX6 (blue) and Vasa (salmon), highlighting the spatial relationship between ATXN2 and the RNA-binding interface. The position of RNA is inferred from the structural alignment with RNA-bound Vasa.

**Figure EV3.**
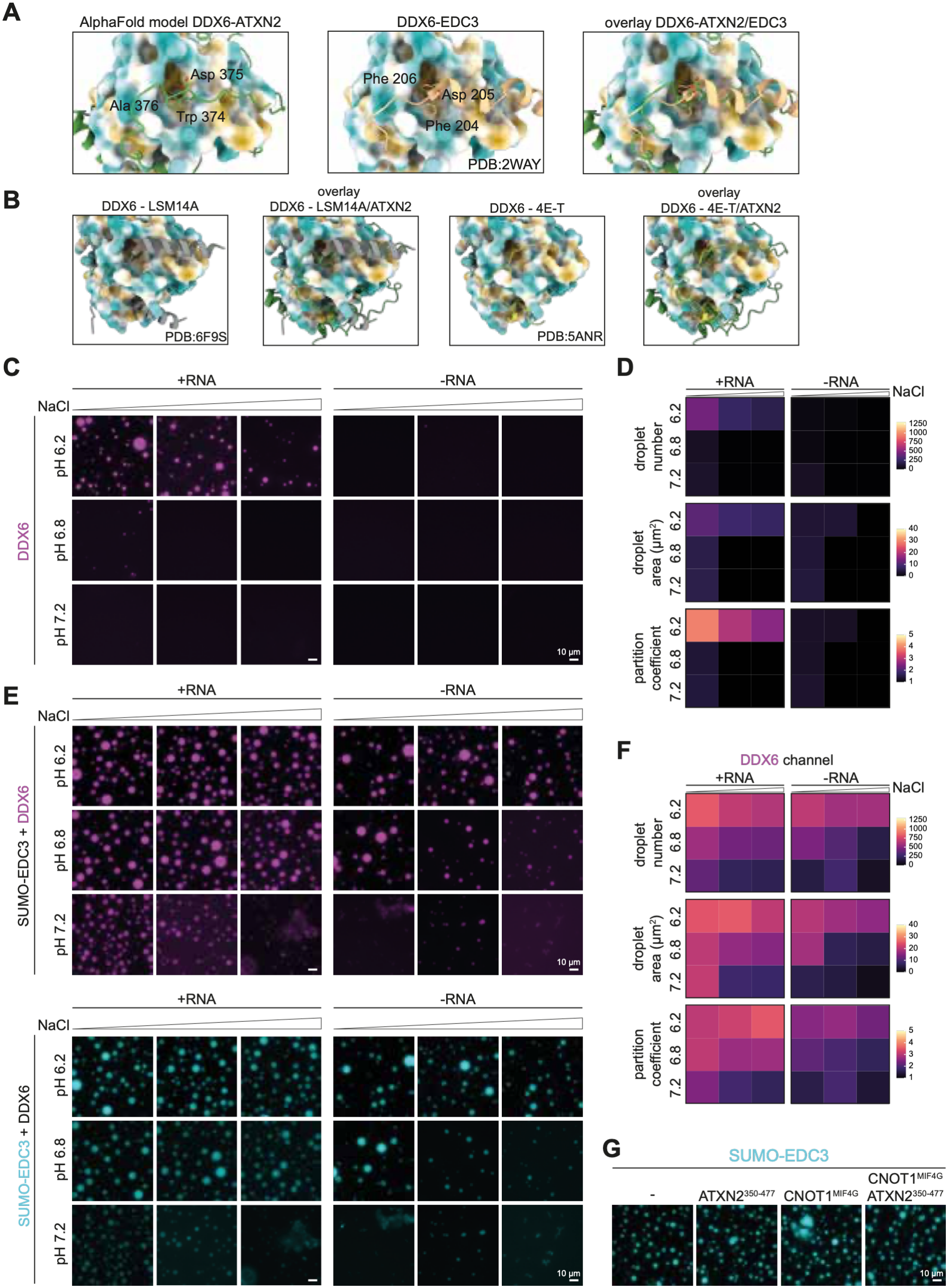
Structural overlap of DDX6-binding interfaces and characterization of EDC3-containing condensates. (A) Structural comparison of the AlphaFold-predicted ATXN2–DDX6 complex with the crystal structure of the DDX6–EDC3 complex (PDB: 2WAY), highlighting overlapping binding surfaces on DDX6. Selected residues at the ATXN2- and EDC3-binding interfaces are indicated. (B) Structural superpositions of the AlphaFold-predicted ATXN2–DDX6 complex with the crystal structures of DDX6 bound to LSM14A (PDB: 6F9S) or 4E-T (PDB: 5ANR), illustrating the overlap between the binding interfaces of these DDX6-interacting proteins. (C) Representative fluorescence microscopy images of DDX6 condensates formed in vitro at pH 6.2, 6.8, and 7.2 and increasing NaCl concentrations (50, 100, and 150 mM), in the presence or absence of RNA. N = 3. Scale bar, 10 µm. (D) Quantification of condensate number, area, and partition coefficient under the conditions shown in (C). N = 3. (E) Individual fluorescence channels of the SUMO-EDC3–DDX6 co-condensates shown in Fig. 3F, displaying DDX6 (magenta) and SUMO-EDC3 (cyan). N = 3. Scale bar, 10 µm. (F) Quantification of condensate number, area, and partition coefficient under the conditions shown in (E), based on the DDX6 fluorescence channel. N = 3. (G) Representative fluorescence microscopy images of SUMO-EDC3 condensates formed at pH 6.2 and 100 mM NaCl in the absence or presence of ATXN2^350-477^ and CNOT1^MIF4G^, individually or in combination. All proteins were used at a concentration of 7.5 µM under the experimental conditions described in Fig. 3H, but in the absence of DDX6. Quantification of condensate number, area, and partition coefficient is shown in Fig. 3I. N = 3. Scale bar, 10 µm.

**Figure EV4.**
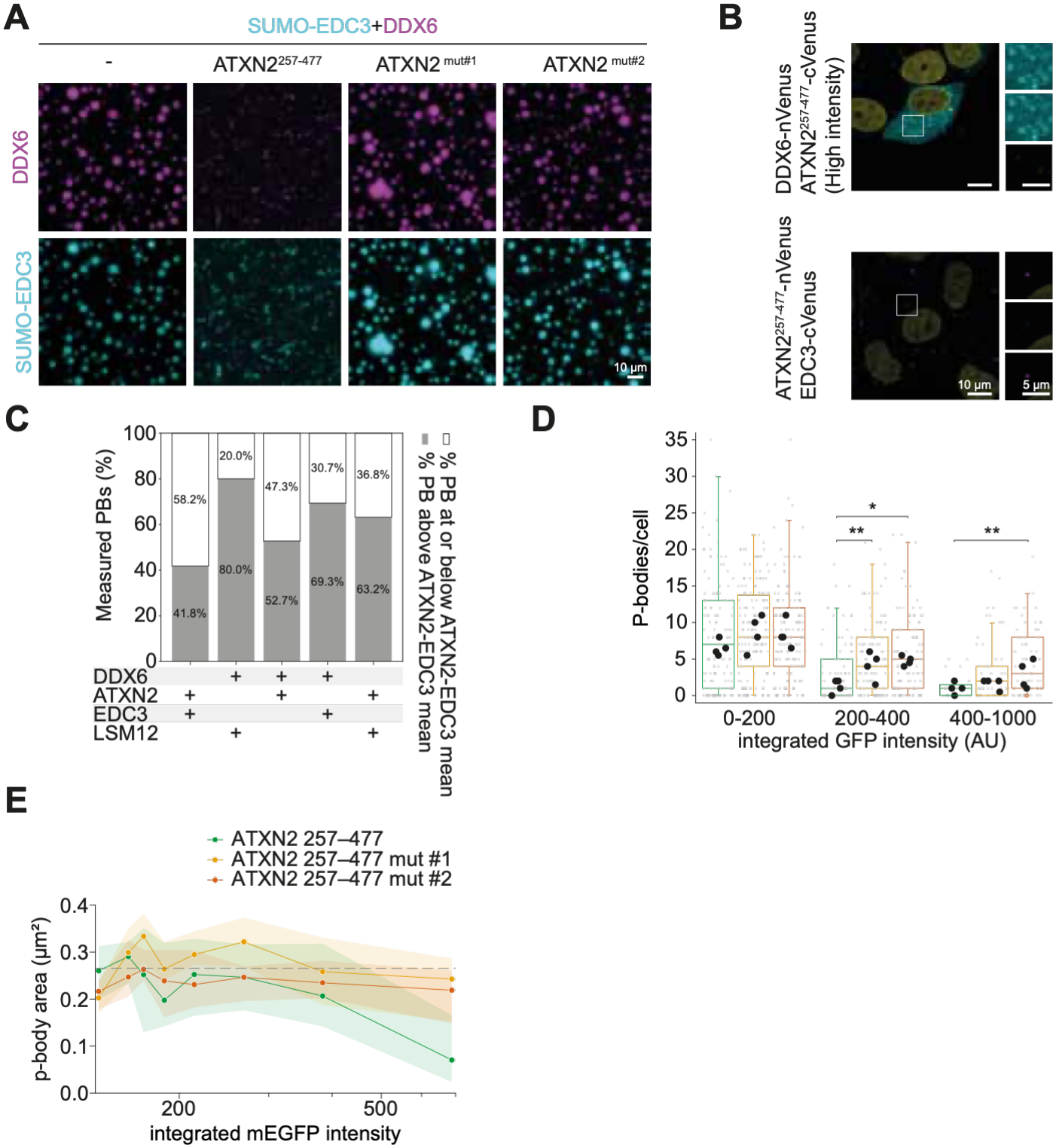
Additional characterization of ATXN2-mediated regulation of DDX6 condensation and P-body organization. (A) Individual fluorescence channels of the SUMO-EDC3–DDX6 co-condensates shown in Fig. 4A, displaying DDX6 (magenta) and SUMO-EDC3 (cyan) in the absence or presence of WT ATXN2^257-477^, mutant #1, or mutant #2. N = 3. Scale bar, 10 µm. (B) Representative fluorescence microscopy images of split-Venus (cyan) complementation between DDX6-VN and ATXN2^257-477^-VC in cells displaying high split-Venus fluorescence, or between ATXN2^257-477^-VN and EDC3-VC, together with the P-body marker DCP1A (magenta). Magnified views of the boxed regions are shown alongside the corresponding images. Scale bars, 10 µm (main images) and 5 µm (magnified views), N = 3. (C) Percentage of P-bodies displaying split-Venus partition coefficients above or below the mean partition coefficient measured for the ATXN2^257-477^–EDC3 condition, for the indicated protein combinations. (D) Quantification of P-body number per cell in cells expressing mEGFP-tagged WT ATXN2^257-477^, mutant #1, or mutant #2, grouped into three expression ranges based on mean GFP fluorescence intensity (0–200, 200–400, and 400–1000 AU). Individual cells are represented by gray points, and black points indicate the means of individual experimental replicates. N = 4. Significance was calculated using paired t-test, P ≤ 0.05 (*), P ≤ 0.01 (**). (E) P-body area as a function of integrated mEGFP fluorescence intensity in cells expressing WT ATXN2^257-477^, mutant #1, or mutant #2. Points represent median values within each fluorescence intensity bin, shaded regions indicate 95% confidence intervals, and the dashed horizontal line indicates the median P-body area in untransfected cells. N = 4.

**Figure EV5.**
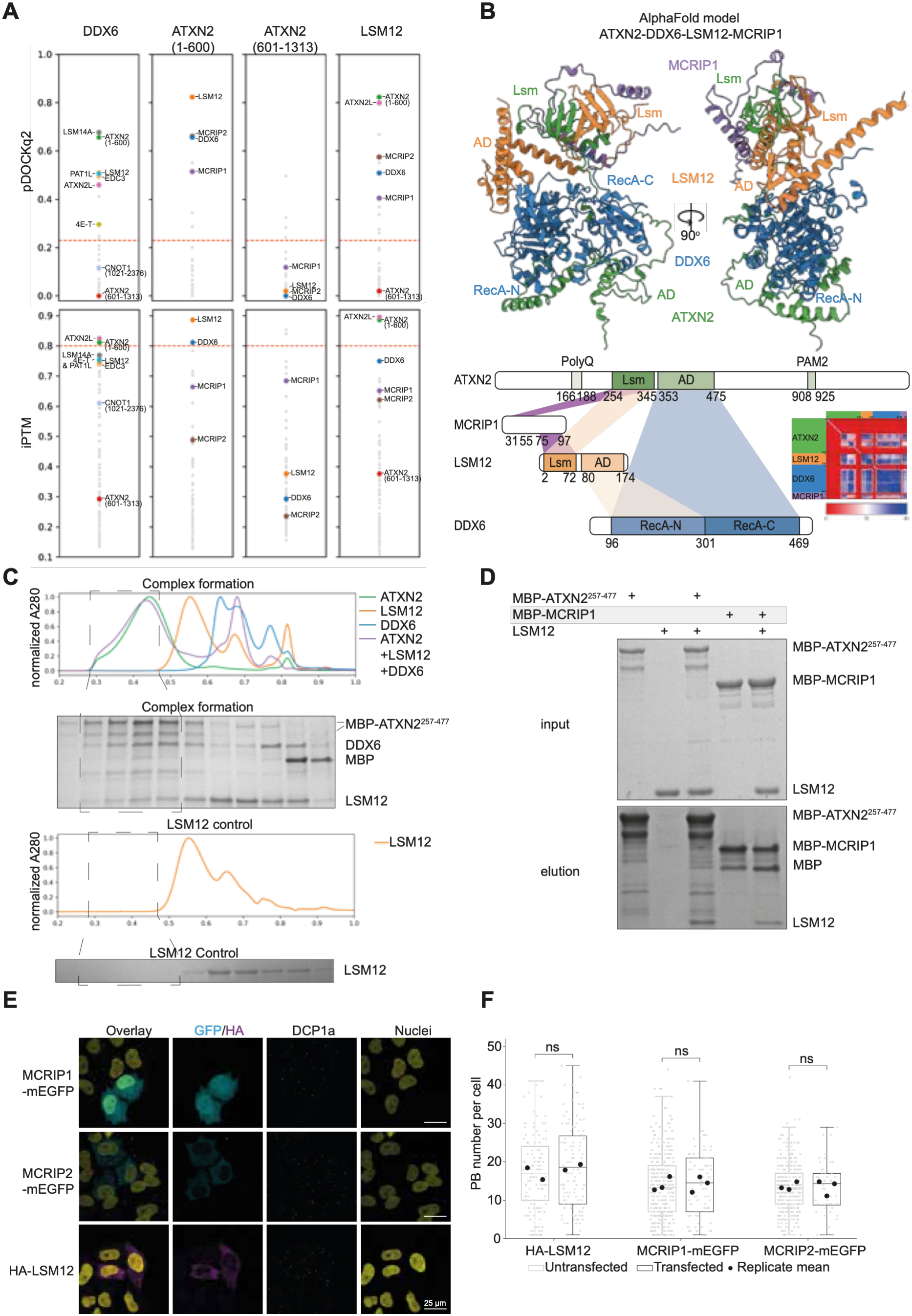
ATXN2–DDX6 interactors LSM12 and MCRIP1/2 do not alter P-body formation. (A) AlphaFold-based interaction screen of BioPlex-identified interaction partners of DDX6, ATXN2 (residues 1–600), ATXN2 (residues 601–1313), and LSM12. Predicted interaction scores are shown as predicted DockQ2 scores (pDockQ2, top) and interface predicted template modeling scores (ipTM, bottom). Dashed red lines indicate thresholds of 0.23 for pDockQ2 and 0.8 for ipTM. (B) AlphaFold-predicted structural model of the ATXN2–DDX6–LSM12–MCRIP1 complex, shown in two orientations rotated by 90°. ATXN2 is shown in green, DDX6 in blue, LSM12 in orange, and MCRIP1 in purple. Schematic representations of the protein domain organization and predicted interprotein interaction regions are shown below, together with the corresponding predicted aligned error (PAE) map. (C) Size-exclusion chromatography analysis of MBP-ATXN2^257-477^, DDX6, and LSM12 individually and in combination. Chromatograms and corresponding SDS–PAGE analyses of collected fractions are shown, together with an LSM12-only control. (D) MBP pulldown assays of LSM12 with MBP-ATXN2^257–477^ or MBP-MCRIP1. Representative input and elution fractions are shown. (E) Representative fluorescence microscopy images of cells transiently expressing MCRIP1-mEGFP, MCRIP2-mEGFP, or HA-LSM12. P-bodies were visualized using the P-body marker DCP1A. Individual fluorescence channels and merged images are shown. Scale bar, 25 µm. (F) Quantification of DCP1A-positive P-bodies per cell in transfected and untransfected cells under the conditions shown in (E). Individual cells are represented by gray points, and black points indicate the means of individual experimental replicates. Statistical significance was assessed using paired t-tests (ns), not significant. Cells > 100, N ≥ 2.

## Bibliography

1. Alberti S & Hyman AA (2021) Biomolecular condensates at the nexus of cellular stress, protein aggregation disease and ageing. Nat Rev Mol Cell Biol 22: 196–213

2. Ayache J, Bénard M, Ernoult-Lange M, Minshall N, Standart N, Kress M & Weil D (2015) P-body assembly requires DDX6 repression complexes rather than decay or Ataxin2/2L complexes. Mol Biol Cell 26: 2579–2595

3. Bearss JJ, Padi SK, Singh N, Cardo-Vila M, Song JH, Mouneimne G, Fernandes N, Li Y, Harter MR, Gard JM, et al (2021) EDC3 phosphorylation regulates growth and invasion through controlling P-body formation and dynamics. EMBO Rep 22: EMBR202050835

4. Boeynaems S, Dorone Y, Zhuang Y, Shabardina V, Huang G, Marian A, Kim G, Sanyal A, Şen N-E, Griffith D, et al (2023) Poly(A)-binding protein is an ataxin-2 chaperone that regulates biomolecular condensates. Mol Cell 83: 2020–2034.e6

5. Brandmann T, Fakim H, Padamsi Z, Youn J, Gingras A, Fabian MR & Jinek M (2018) Molecular architecture of LSM14 interactions involved in the assembly of mRNA silencing complexes. EMBO J 37: EMBJ201797869

6. Braun GA, Kumar R, Hinnebusch AG & Gross JD (2026) Deadenylation and decapping factors cooperatively stimulate biochemical activities of DEAD-box ATPase Dhh1. Nucleic Acids Res 54: gkag908

7. Chu C & Rana TM (2006) Translation Repression in Human Cells by MicroRNA-Induced Gene Silencing Requires RCK/p54. PLoS Biol 4: e210

8. Coller J & Parker R (2005) General Translational Repression by Activators of mRNA Decapping. Cell 122: 875–886

9. Costa RG, Conceição A, Matos CA & Nóbrega C (2024) The polyglutamine protein ATXN2: from its molecular functions to its involvement in disease. Cell Death Dis 15: 415

10. Damman R, Schütz S, Luo Y, Weingarth M, Sprangers R & Baldus M (2019) Atomic-level insight into mRNA processing bodies by combining solid and solution-state NMR spectroscopy. Nat Commun 10: 4536

11. Decker CJ & Parker R (2012) P-Bodies and Stress Granules: Possible Roles in the Control of Translation and mRNA Degradation. Cold Spring Harb Perspect Biol 4: a012286

12. Decker CJ, Teixeira D & Parker R (2007) Edc3p and a glutamine/asparagine-rich domain of Lsm4p function in processing body assembly in Saccharomyces cerevisiae. J Cell Biol 179: 437–449

13. Dörner K, Gut MJ, Overwijn D, Cao F, Siketanc M, Heinrich S, Beuret N, Meyer J, Sharpe T, Lindorff-Larsen K, et al (2025) Fluorescent protein and peptide tags alter condensate formation and dynamics in vivo and in vitro. EMBO Rep 27: 89–121

14. Elbaum-Garfinkle S, Kim Y, Szczepaniak K, Chen CC-H, Eckmann CR, Myong S & Brangwynne CP (2015) The disordered P granule protein LAF-1 drives phase separation into droplets with tunable viscosity and dynamics. Proc Natl Acad Sci 112: 7189–7194

15. Elden AC, Kim H-J, Hart MP, Chen-Plotkin AS, Johnson BS, Fang X, Armakola M, Geser F, Greene R, Lu MM, et al (2010) Ataxin-2 intermediate-length polyglutamine expansions are associated with increased risk for ALS. Nature 466: 1069–1075

16. Ernoult-Lange M, Baconnais S, Harper M, Minshall N, Souquere S, Boudier T, Bénard M, Andrey P, Pierron G, Kress M, et al (2012) Multiple binding of repressed mRNAs by the P-body protein Rck/p54. RNA 18: 1702–1715

17. Evans R, O’Neill M, Pritzel A, Antropova N, Senior A, Green T, Žídek A, Bates R, Blackwell S, Yim J, et al (2022) Protein complex prediction with AlphaFold-Multimer. bioRxiv: 2021.10.04.463034

18. Hondele M, Sachdev R, Heinrich S, Wang J, Vallotton P, Fontoura BMA & Weis K (2019) DEAD-box ATPases are global regulators of phase-separated organelles. Nature 573: 144– 148

19. Huttlin EL, Bruckner RJ, Navarrete-Perea J, Cannon JR, Baltier K, Gebreab F, Gygi MP, Thornock A, Zarraga G, Tam S, et al (2021) Dual proteome-scale networks reveal cell-specific remodeling of the human interactome. Cell 184: 3022–3040.e28

20. Huynh DP, Bigio MRD, Ho DH & Pulst S (1999) Expression of ataxin-2 in brains from normal individuals and patients with Alzheimer’s disease and spinocerebellar ataxia 2. Ann Neurol 45: 232–241

21. Iserman C, Altamirano CD, Jegers C, Friedrich U, Zarin T, Fritsch AW, Mittasch M, Domingues A, Hersemann L, Jahnel M, et al (2020) Condensation of Ded1p Promotes a Translational Switch from Housekeeping to Stress Protein Production. Cell 181: 818–831.e19

22. Jumper J, Evans R, Pritzel A, Green T, Figurnov M, Ronneberger O, Tunyasuvunakool K, Bates R, Žídek A, Potapenko A, et al (2021) Highly accurate protein structure prediction with AlphaFold. Nature 596: 583–589

23. Kaehler C, Isensee J, Nonhoff U, Terrey M, Hucho T, Lehrach H & Krobitsch S (2012) Ataxin-2-Like Is a Regulator of Stress Granules and Processing Bodies. PLoS ONE 7: e50134

24. Kaiser C, Dobrikova EY, Bradrick SS, Shveygert M, Herbert JT & Gromeier M (2008) Activation of cap-independent translation by variant eukaryotic initiation factor 4G in vivo. RNA 14: 2170–2182

25. Kamenska A, Simpson C, Vindry C, Broomhead H, Bénard M, Ernoult-Lange M, Lee BP, Harries LW, Weil D & Standart N (2016) The DDX6–4E-T interaction mediates translational repression and P-body assembly. Nucleic Acids Res 44: 6318–6334

26. Key J, Almaguer-Mederos L-E, Kandi AR, Sen N-E, Gispert S, Köpf G, Meierhofer D & Auburger G (2025) ATXN2L primarily interacts with NUFIP2, the absence of ATXN2L results in NUFIP2 depletion, and the ATXN2-polyQ expansion triggers NUFIP2 accumulation. Neurobiol Dis 209: 106903

27. Kozlov G, Safaee N, Rosenauer A & Gehring K (2010) Structural Basis of Binding of P-body-associated Proteins GW182 and Ataxin-2 by the Mlle Domain of Poly(A)-binding Protein*. J Biol Chem 285: 13599–13606

28. Lee J, Yoo E, Lee H, Park K, Hur J-H & Lim C (2017) LSM12 and ME31B/DDX6 Define Distinct Modes of Posttranscriptional Regulation by ATAXIN-2 Protein Complex in Drosophila Circadian Pacemaker Neurons. Mol Cell 66: 129–140.e7

29. Li L, Wang M, Huang L, Zheng X, Wang L & Miao H (2024) Ataxin-2: a powerful RNA-binding protein. Discov Oncol 15: 298

30. Luo Y, Na Z & Slavoff SA (2018) P-Bodies: Composition, Properties, and Functions. Biochemistry 57: 2424–2431

31. Majerciak V, Zhou T, Kruhlak MJ & Zheng Z-M (2023) RNA helicase DDX6 and scaffold protein GW182 in P-bodies promote biogenesis of stress granules. Nucleic Acids Res 51: 9337–9355

32. Mathys H, Basquin J, Ozgur S, Czarnocki-Cieciura M, Bonneau F, Aartse A, Dziembowski A, Nowotny M, Conti E & Filipowicz W (2014) Structural and Biochemical Insights to the Role of the CCR4-NOT Complex and DDX6 ATPase in MicroRNA Repression. Mol Cell 54: 751–765

33. Meng EC, Goddard TD, Pettersen EF, Couch GS, Pearson ZJ, Morris JH & Ferrin TE (2023) UCSF ChimeraX: Tools for structure building and analysis. Protein Sci 32: e4792

34. Minshall N, Kress M, Weil D & Standart N (2009) Role of p54 RNA helicase activity and its C-terminal domain in translational repression, P-body localization and assembly. Mol Biol Cell 20: 2464–72

35. Mirdita M, Schütze K, Moriwaki Y, Heo L, Ovchinnikov S & Steinegger M (2022) ColabFold: making protein folding accessible to all. Nat Methods 19: 679–682

36. Montpetit B, Seeliger MA & Weis K (2012) Analysis of DEAD-box proteins in mRNA export. Methods Enzymol 511: 239–54

37. Montpetit B, Thomsen ND, Helmke KJ, Seeliger MA, Berger JM & Weis K (2011) A conserved mechanism of DEAD-box ATPase activation by nucleoporins and InsP6 in mRNA export. Nature 472: 238–242

38. Mugler CF, Hondele M, Heinrich S, Sachdev R, Vallotton P, Koek AY, Chan LY & Weis K (2016) ATPase activity of the DEAD-box protein Dhh1 controls processing body formation. Elife 5: e18746

39. Nonhoff U, Ralser M, Welzel F, Piccini I, Balzereit D, Yaspo M-L, Lehrach H & Krobitsch S (2007) Ataxin-2 Interacts with the DEAD/H-Box RNA Helicase DDX6 and Interferes with P-Bodies and Stress Granules. Mol Biol Cell 18: 1385–1396

40. Nott TJ, Petsalaki E, Farber P, Jervis D, Fussner E, Plochowietz A, Craggs TD, Bazett-Jones DP, Pawson T, Forman-Kay JD, et al (2015) Phase Transition of a Disordered Nuage Protein Generates Environmentally Responsive Membraneless Organelles. Mol Cell 57: 936–947

41. Overwijn D, Dörner K, Almeida C de, Müller M, Mironov A, Ivanek R, Skrinjar P, Gut MJ, Solheim I, Beuret N, et al (2026) PAIP1 couples mRNA export to cytoplasmic mRNP remodeling and poly(A) homeostasis. bioRxiv: 2026.07.31.742013

42. Overwijn D & Hondele M (2023) DEAD-box ATPases as regulators of biomolecular condensates and membrane-less organelles. Trends Biochem Sci 48: 244–258

43. Ozgur S, Basquin J, Kamenska A, Filipowicz W, Standart N & Conti E (2015) Structure of a Human 4E-T/DDX6/CNOT1 Complex Reveals the Different Interplay of DDX6-Binding Proteins with the CCR4-NOT Complex. Cell Rep 13: 703–711

44. Paulson HL, Shakkottai VG, Clark HB & Orr HT (2017) Polyglutamine spinocerebellar ataxias — from genes to potential treatments. Nat Rev Neurosci 18: 613–626

45. Riggs CL, Kedersha N, Ivanov P & Anderson P (2020) Mammalian stress granules and P bodies at a glance. J Cell Sci 133: jcs242487

46. Ripin N & Parker R (2023) Formation, function, and pathology of RNP granules. Cell 186: 4737–4756

47. Ripin N, Vasconcelos LM de, Ugay DA & Parker R (2024) DDX6 modulates P-body and stress granule assembly, composition, and docking. J Cell Biol 223: e202306022

48. Sanders DW, Kedersha N, Lee DSW, Strom AR, Drake V, Riback JA, Bracha D, Eeftens JM, Iwanicki A, Wang A, et al (2020) Competing Protein-RNA Interaction Networks Control Multiphase Intracellular Organization. Cell 181: 306–324.e28

49. Sengoku T, Nureki O, Nakamura A, Kobayashi S & Yokoyama S (2006) Structural Basis for RNA Unwinding by the DEAD-Box Protein Drosophila Vasa. Cell 125: 287–300

50. Sharif H, Ozgur S, Sharma K, Basquin C, Urlaub H & Conti E (2013) Structural analysis of the yeast Dhh1–Pat1 complex reveals how Dhh1 engages Pat1, Edc3 and RNA in mutually exclusive interactions. Nucleic Acids Res 41: 8377–8390

51. Tauriello G, Waterhouse AM, Haas J, Behringer D, Bienert S, Garello T & Schwede T (2025) ModelArchive: A Deposition Database for Computational Macromolecular Structural Models. J Mol Biol 437: 168996

52. Tishinov K & Spang A (2021) The mRNA decapping complex is buffered by nuclear localization. J Cell Sci 134

53. Tritschler F, Braun JE, Eulalio A, Truffault V, Izaurralde E & Weichenrieder O (2009) Structural Basis for the Mutually Exclusive Anchoring of P Body Components EDC3 and Tral to the DEAD Box Protein DDX6/Me31B. Mol Cell 33: 661–668

54. Wang J-Y, Liu Y-J, Zhang X-L, Liu Y-H, Jiang L-L & Hu H-Y (2024) PolyQ-expanded ataxin-2 aggregation impairs cellular processing-body homeostasis via sequestering the RNA helicase DDX6. J Biol Chem 300: 107413

55. Weber R & Chang C-T (2024) Human DDX6 regulates translation and decay of inefficiently translated mRNAs. eLife 13: RP92426

56. Yokoshi M, Li Q, Yamamoto M, Okada H, Suzuki Y & Kawahara Y (2014) Direct Binding of Ataxin-2 to Distinct Elements in 3′ UTRs Promotes mRNA Stability and Protein Expression. Mol Cell 55: 186–198

57. Yu D, Chojnowski G, Rosenthal M & Kosinski J (2022) AlphaPulldown—a python package for protein–protein interaction screens using AlphaFold-Multimer. Bioinformatics 39: btac749

58. Zhang S, Zhang Y, Chen T, Hu H-Y & Lu C (2025) The LSmAD Domain of Ataxin-2 Modulates the Structure and RNA Binding of Its Preceding LSm Domain. Cells 14: 383

